# Computational evaluation of taxanes specificity against β-tubulin isotypes and anti-apoptotic proteins (BCL-2, BCL-XL and MCL-1)

**DOI:** 10.64898/2026.12.25.775434

**Authors:** Natesan Sundaresan, Selvendran Subalakshmi Tashina, Prabu Manoharan, Konda Mani Saravanan, Amit Kumar Sahu, Enthai Ganeshan Jagan, Mohan Pandi

## Abstract

Microtubules are key targets for cancer chemotherapy. Taxanes, such as paclitaxel, docetaxel and cabazitaxel, stabilize microtubules and interfere with mitotic progression. However, resistance to these agents remains a significant clinical challenge. Several mechanisms have been associated with taxane resistance, including altered expression of β-tubulin isotypes, particularly βIII-tubulin mutations, and dysregulated apoptotic pathways. Nevertheless, the molecular determinants of taxane selectivity among β-tubulin isotypes remain poorly characterized, and the potential of naturally occurring taxanes to target both tubulin isotypes and anti-apoptotic proteins has received limited investigation. In this study, computational methods were used to assess the binding selectivity and anticancer potential of naturally occurring taxanes against human β-tubulin isotypes and selected anti-apoptotic proteins. Structural data for 254 naturally occurring taxanes were obtained from the TaxKB database. Homology models of the β-tubulin isotypes were constructed, and docking analyses were performed to compare the predicted binding affinities and interaction profiles of the taxanes across the selected targets. Several taxanes exhibited higher predicted binding affinities than paclitaxel for specific β-tubulin isotypes. Five compounds (7-Epi-10-deacetyltaxuyannanine A; 7-Xylosyltaxol; 9alpha, 10beta, 13alpha-Triacetoxy-5alpha-cinnamoyl taxa-4(20), 11-diene; 10-Deacetylcephalomanine; and Taxol-2’, 7-diacetate) showed promising predicted binding profiles against βIII-tubulin and the selected anti-apoptotic proteins, suggesting potential for dual targeting. Six additional compounds ((+)-2alpha-Acetoxy, 2’, 7-diacetoxy-1-hydroxyaustropicatine; 1-acetoxy-5-deacetylbaccatin I; 1-Acetylbaccatin 4; 2-Deacetoxytaxinine B; Taxachitriene B; and Taxuspine H) showed relatively favourable predicted binding profiles against the anti-apoptotic proteins but lower affinities for β-tubulin. Overall, these findings highlight the diversity of predicted target preferences among naturally occurring taxanes and identify candidates for further study in paclitaxel-resistant cancers, particularly those involving altered β-tubulin isotype expression and dysregulated apoptotic pathways. Further experimental validation and structure-guided optimization will enhance their therapeutic efficacy as standalone or combinatorial agents against paclitaxel resistant and recalcitrant cancers.

## 1. Introduction

An epochal breakthrough in the treatment of cancer touted as “modern disease par excellence” (Bynum and Porter, 2005), was the birth of chemotherapy in the mid-1900s and the subsequent evolution of modern medical therapies (Falzone *et al*, 2018). Currently, effective cancer treatments involve one or combinations of the different methods such as surgery, radiation therapy, chemotherapy, immunotherapy, hormone therapy, stem cell transplantation, etc. Chemotherapy remains an effective method and integral part of most cancer treatment regime. The most commonly used chemo drugs are, Taxanes (paclitaxel, docetaxel, cabazitaxel, etc.), anthracyclines (doxorubicin, epirubicin, etc.), platinum agents (cisplatin, carboplatin, etc.), vinorelbine (navelbine), capecitabine (xeloda), gemcitabine (gemzar), etc. Among the various classes of anticancer drugs, microtubule-interacting agents have been widely documented as successful therapeutics against most cancers. Several microtubule-interacting agents have been clinically approved, and others are under development (Bacher *et al*., 2001; Albrethsen *et al*., 2013). Targeting the spindle microtubules efficiently blocks the cell division in mitosis and initiate programmed cell death by engaging the intact surveillance mechanisms (Checchi *et al*., 2003). Some of the well-characterized and clinically used antimitotic drugs of natural origin, includes, the taxanes (docetaxel, paclitaxel, etc,), vinca alkaloids (vinblastine, vincristine, vinorelbine, etc.) and colchicines/podophyllotoxins. These agents either hinder the tubulin polymerization (colchicines/vinca alkaloids) or arrest the depolymerisation of microtubules (taxanes) (Bacher *et al*., 2001, Dostál and Libusová, 2014).

Molecular mechanisms of microtubule assembly and disassembly are intriguing and are of high relevance for developing new antimitotic drugs. Microtubules, a key component of all eukaryotic cells, form an integral constituent of the cytoskeleton, participate in a majority of cellular functions, including mitosis, morphogenesis, intracellular trafficking of organelles and secretions. They form scaffolds upon which motor and structural proteins attach to do their work throughout the cell (Baloglu *et al*., 2001). Microtubules are composed of repeating α - β tubilin heterodimers, assembled end to end into linear protofilaments that tend to associate laterally to form microtubule. In mammalian system, six α-tubulins and eight β-tubulins isotypes exhibiting difference in both sequence and tissue-specific expression patterns were observed (Banerjee, 2002; Bhattacharya and Cabral, 2004; Das *et al*., 2012; Kumbhar *et al*. 2016; Pamula *et al*., 2016).

Microtubule targeting drugs imparts stabilization / destabilization of the microtubules in the spindle assembly, by interacting with the β tubulin of the microtubules (Baloglu *et al*., 2001; Amos and Schlieper, 2005). As a consequence of altered microtubule dynamics, cell division may be altered or blocked, often leading to a block of the cell cycle at G2/M and prolonged cell cycle arrest results in accumulation of DNA aberrations which ultimately leads to induction of apoptosis (Cunningham *et al*., 2005; Orth *et al*., 2012). Apoptosis is a cellular process that leads to the death of damaged cells by permeabilizing the outer membrane of the mitochondrion. Mitochondrial outer membrane permeability increases the release of mitochondrial factors such as cytochrome c in the cytosol. Cytochrome c promotes apoptosome formation and activation of the caspase cascade causing cellular demolition. The permeabilizations of mitochondrial membranes are regulated by BCL-2 family proteins which are categorized into pro-apoptotic and anti-apoptotic based on their function. An excess of anti-apoptotic proteins can prevent apoptosis on the contrary hindrance of their function by binding of pro-apoptotic molecules or proteins after being activated by cellular stress signals leads to activation of apoptosis cascade that result in cell death (Arisan *et al*., 2010; Dalafave and Prisco, 2010).

Paclitaxel and taxanes popularity as a antimitotic drug has been attributed to its dual roles, as microtubule-stabilizing agents effect G2/M cell cycle arrest and induces apoptosis by inhibiting the anti-apoptotic proteins (McGrogan *et al*., 2008; Dalafave and Prisco, 2010; Adams and Cory, 2007; Berger *et al*. 2016; Carrington *et al*., 2017). Other compounds such as eopthilone B appear to affect mitosis alone (Amos and Lijwe, 1999). Despite the wide success of paclitaxel, as a chemotherapeutic in cancer treatment, development of paclitaxel resistance has been a raising concern. Mutations in cell cycle regulating genes and tubilins, their isotype profile variation, over expression of anti-apoptotic proteins and other cell survival proteins have been identified as the underlying mechanisms of drug resistance (Blade *et al*., 1999; Beck *et al*., 2000; Orr *et al*., 2003; Banerjee, 2002; Kavallaris, 2010; Natarajan and Senapati, 2012; Chellasamy and Mohammed, 2013; Parker *et al*., 2014). A change in the drug regime or a combinatorial drug regime to treat drug-resistant cancers have been successful in several cases, nevertheless search for effective chemotherapeutic agents against drug-resistant cancer continues. The search for a new tubulin-binding drug is both important and promising for the therapeutic management of recalcitrant cancer types (Checchi *et al*., 2003; Hari *et al*., 2006). The success story of paclitaxel and other taxanes (docetaxel, cabazitaxel, etc.,) renders a strong impetus to explore the efficiency of next generation of taxanes and their analogs against different type of cancers and resistant cancer. Approximately 10 more taxanes are in either Phase I or Phase II clinical trials and another 23 taxanes are in preclinical development. These efforts have led to the isolation of many naturally occurring compounds belonging to taxane family and exploration of their potential in cancer treatment (Hao *et al*., 2013).

More than 500 taxanes of both natural origin and synthetic analogs were reported (Baloglu and Kingston, 1999; Murugan *et al.,* 2015). Most of these taxanes functions are unknown or poorly characterized. The experimental validations of their functions are greatly hampered owing to the inadequacy in the yield/production of these taxanes which in fact is a herculean task. Computational approaches offer a promising and efficient alternatives strategy to scrutinize and shortlist the potential taxanes which could be taken of experimental validation. Such rational guided natural product screening is most sought after in drug development programs which are of both time and economical concern. Computational approaches can be applied at different stages of the drug-design and development process: in an early stage, these focus on reducing the number of possible ligands, while at the end, during lead-optimization stages, the emphasis is on decreasing experimental costs and reducing times (Alonso *et al*., 2006). Based upon rationale, this study intended to explore the cytotoxic potential of taxane analogs using *in-silico* approaches. Taxane analogs catalogued in TaxKB database were evaluated against different β-tubulin isotypes and anti-apoptotic proteins through computational analysis (sequence analysis, homology modelling and molecular docking) to identify potential lead candidates for experimental testing against paclitaxel resistant and recalcitrant cancer models in future.

## 2. Materials and methods

### 2.1. Data set

Anti-apoptotic protein (BCL-2 (PDB ID: 4IEH), BCL-XL (PDB ID: 2YXJ) and MCL-1 (PDB ID: 5FDO)) and tubulin template (PDB ID: 1JFF) crystal structures were retrieved from Protein Data Bank (PDB). The heteroatoms and substrates were removed from crystal structure. Amino acid sequences corresponding to the different β-tubulin isotypes (βI (18088719), βII (29788768), βIII (1297274), βIV (135470), βV (14210536), βVI(62903515), βVII (1857526) and βVIII (42558279)) were retrieved from the NCBI (Huzil *et al*., 2006; Santoshi and Naik, 2014). Totally 254 natural taxanes SMILES were collected from TaxKB database (http://bioinfo.au-kbc.org.in/taxane/Taxkb/) (Murugan *et al*., 2015). These natural taxanes SMILES were then converted to three-dimensional structures using Molinspiration Galaxy 3D structure generator v2018.01 beta (https://www.molinspiration.com/cgi-bin/galaxy).

### 2.2. Sequence alignment

Multiple sequence alignment was done using ClustalW (https://www.genome.jp/tools-bin/clustalw). The output was used to model the β-tubulin isotypes and plot the composition logo (http://weblogo.threeplusone.com/create.cgi) of active residues in the taxane binding pockets of β-tubulin isotypes and BH3 binding domain of anti-apoptotic proteins.

### 2.3. Homology modelling

The missing residues of the β-tubulin template (PDB ID: 1JFF) structure were added using the SPDBV and energy minimized using GROMACS 4.5.7 package. The three-dimensional structures of the eight different β-tubulin isotypes were modelled using 1JFF as a template through CHAINSAW in the CCP4i GUI. The modeling procedure involves generation of pair-wise alignment of the target and template sequences, which is used as the input data to generate a three dimensional model containing all main chain and side chain non-hydrogen atoms (Stein *et al*., 2008). All the modelled tubulin isotypes structure were energy minimized by employing the OPLS-AA force field with 300 steps of steepest descent minimization algorithm using GROMACS 4.5.7 package. Energy minimization optimizes all the distorted geometries of the modelled protein. The quality and structural stereochemistry of the predicted models were evaluated using PROCHECK, ERRAT and verify 3D in SAVES (https://servicesn.mbi.ucla.edu/SAVES/). Z-score analysis was performed in ProSA web server (Aguayo-Ortiz *et al*., 2013). Visual examination of the modelled structures was performed by superimposing with the template structure, using PyMOL (https://pymol.org/2/) (Das *et al*., 2003).

### 2.4. Ligand preparation

The ligands were energy minimized using cvff force field present in Insight II and were converted to SYBYL mol2 format for docking studies. The ligand names and numbering used in this study was listed in **Supplementary Table S1**. Ligand properties, such as violations of Rule of 5, polar surface area, number of oxygens/nitrogens/amines/hydroxyls, molecular volume, etc., were determined using Molinspiration). The drug-likeness properties of ligands was evaluated through Molinspiration and OSIRIS properties explorer (Dalafave and Prisco, 2010).

### 2.5. Molecular docking

Molecular docking studies were performed in order to identify the binding specificity of taxanes against the taxol binding pockets of β-tubulin isotypes and BH3binding domains of anti-apoptotic proteins. Energy minimized natural taxanes were docked to the active site. The ligand poses were ranked using force field based and empirical scoring functions available in GOLD 5.2.1 (genetic optimization in ligand docking). The binding pocket was defined using the crystallographic coordinates of the residues within 10Å radius from the GLY235 for β-tubulin isotypes, PHE112 for BCL-2, PHE146 for BCL-XL and PHE270 for MCL-1. The GOLD run comprises 100,000 genetic operations on an initial population of 100 members divided into five subpopulations (number of islands 5). The annealing parameters of fitness function were set at 4.0 for van der Waals forces and 2.5 for hydrogen bonding. A niche size of 2 and a selection pressure of 1.1 were used. The early termination option was turned off and scoring was performed using the GoldScore and ChemScore functions (Vijayan *et al*., 2009, Prasad and Palanivelu 2014).

### 2.6. C_score_ based ligand pruning

In protein-ligand docking experiments, the set of assumptions, simplifications and guiding principles vary among the different scoring functions. Also, large molecules tend to form numerous hypothetical interactions and are prone to generate better scores than the smaller compounds. Normalizing the bias resulting from molecular weights and employing a consensus scoring scheme is beneficial to account the information and balance the errors from both methods. The normalization factor accounting the bias resulting from molecular weight was computed using the formula: Standardized score = raw score / N^1/2^ where, N represents the number of heavy atoms in the molecule. The standardized score were further scaled to unit variance using average of auto scaled scores method to enable different scores to be used simultaneously regardless of the difference between them. Scaling was performed using the following formula: scaled_score_ = (X - X_min_) / (X_max_ - X_min_). The consensus score for a protein-ligand interaction was calculated using the formula: consensus score (C_score_) = ∑ scaled_scores_ / N. wher, N represents the numbers of scoring functions used for the C_score_ generation (Vijayan *et al*., 2009). C_score_ of potential ligands were graphically represented using Matrix2png (Pavlidis and Noble, 2003) and summary of the ligands specificities were represented using GraphPad Prism 6.

### 2.7. Ligand - protein interaction analysis

The docked ligand – protein interactions were analyzed using Protein-Ligand Interaction Profiler (https://projects.biotec.tu-dresden.de/plip-web/plip) and the docked pose was analyzed using PyMOL (https://pymol.org/2/) to visualize the interacting active site residues (through H-bonding, hydrobhobic and salt bridges) with the bound ligands.

## 3. Results

Homology modelling and molecular docking was employed in this study to analyze the taxanes binding specificity against the paclitaxel and BH3 binding pockets of 8 different β-tubulin isotypes and anti-apoptotic proteins such as BCL-2, BCL-XL and MCL-1 respectively.

### 3.1. Homology modelling

The β-tubulin isotypes employed in this study were modelled through homology modeling using 1JFF crystal structure as template. Partial sequence alignment of the β-tubulin isotypes shows acceptable percentage of identity with that of the template sequence (βI 95.95, βII 98.65, βIII 92.58, βIV 95.05, βV 90.79, βVI 78.65, βVII 84.30, βVIII 88.29). Superimposition of the modelled structures was depicted in **Fig. 1**. The sequence identity among the β-tubulin isotypes ranged from 77.25 to 95.27%. Even though considerable variations were observed in these sequences, high conservation of active site residues was detected in paclitaxel binding pockets (**Fig. 2**).

**Fig. 1.**
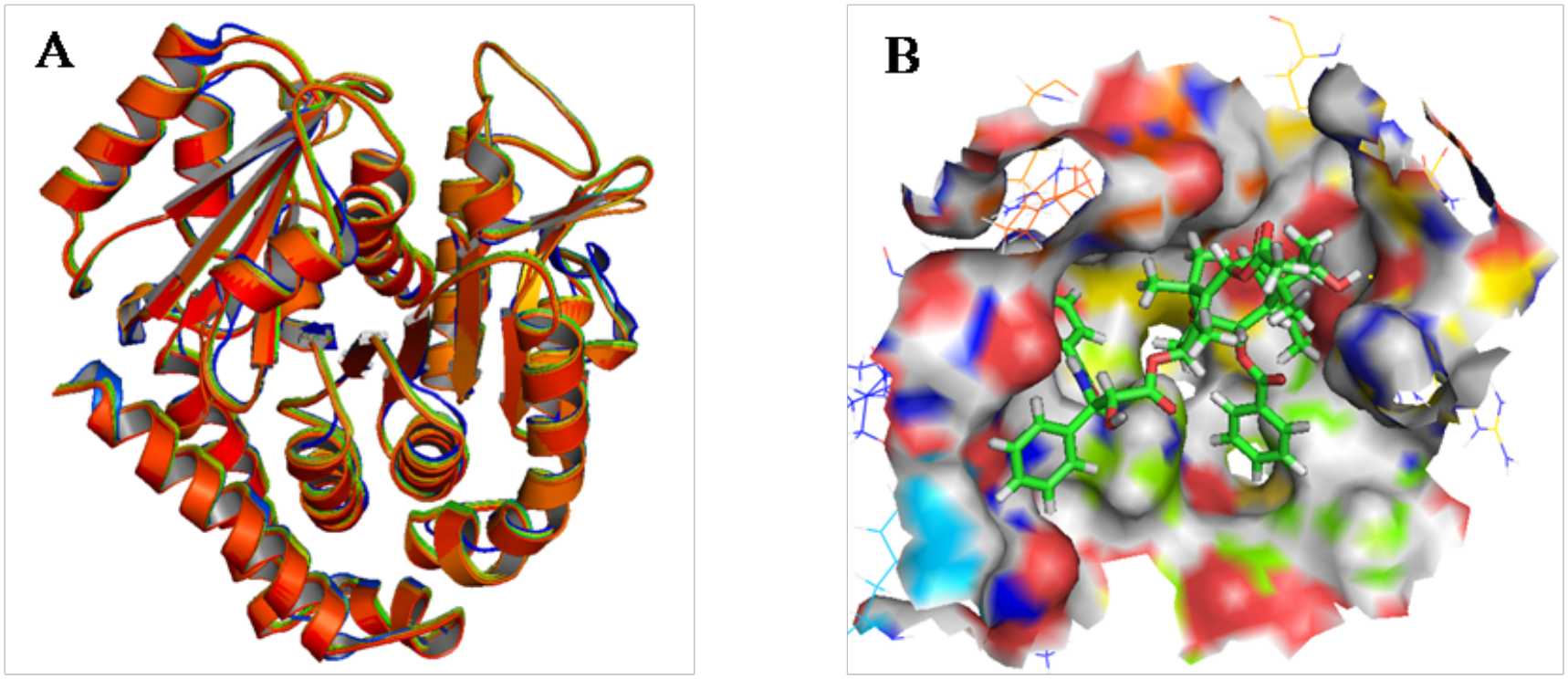
(A) Superimposed three-dimensional structure of β-tubulin isotypes. The template 1JFF was denoted in red. βI – βVIII were represented in green, blue, yellow, magenta, cyan, orange, wheat and white colors respectively. (B) Schematic representation of paclitaxel binding pocket in β-tubulin isotypes.

**Fig. 2.**
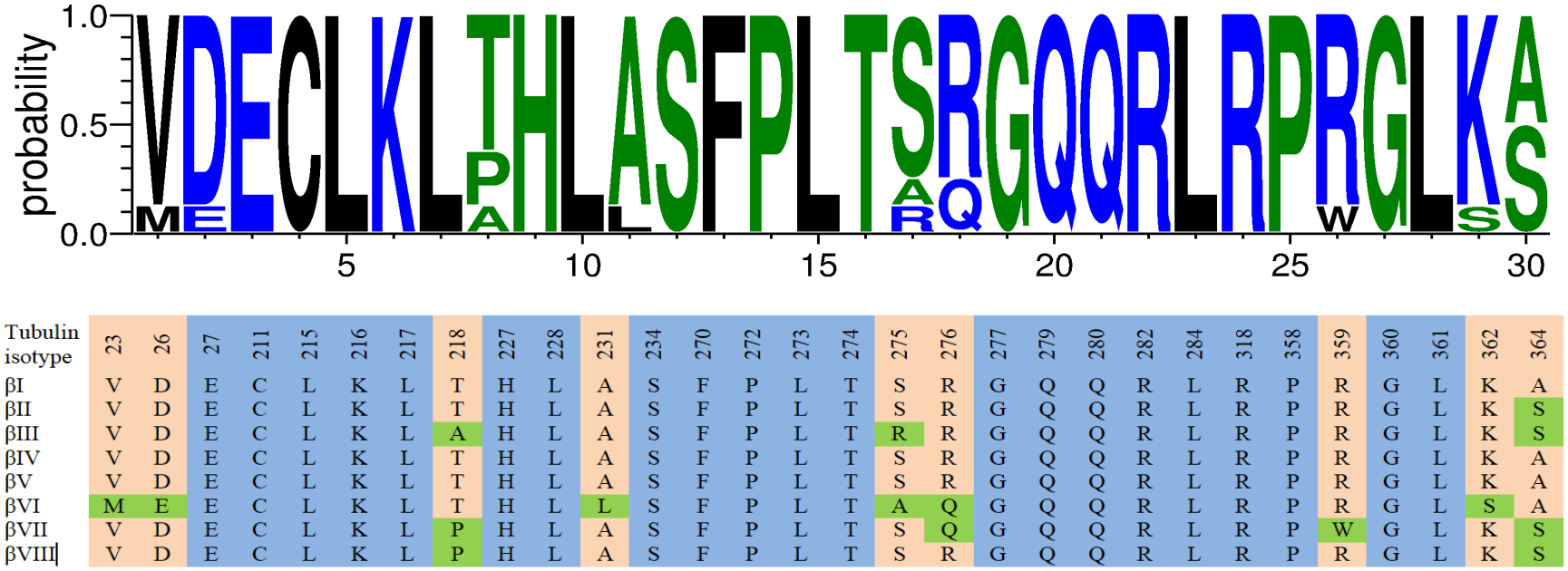
Sequence logo plot and alignment of paclitaxel binding site residues depicts the sequence variations at paclitaxel binding pockets in β-tubulin isotypes. Single letter represents the amino acids.

### 3.2. Structural validation of β-tubulin isotypes

The structure quality and stereochemistry of the modelled β-tubulin isotypes were analyzed and data provided in **Table 1** and **Supplementary Fig. S1**. The Ramachandran plot analysis indicates greater than 98% reliability for amino acids found in the allowed regions of the plots. Similarly, the Z-score ranged -9.34 to -9.93; in verify 3D, 92.72 to 96.01 residues had averaged 3D-1D score ≥ 0.2 and overall ERRAT quality factor ranged 82.452 to 86.232. All these results strongly suggest that the modelled structures are correct and were suitable for molecular docking studies.

**Table 1.** Summarize the stereochemistry and quality of the β-tubulin isotypes.

| **Parameters** | **Isotype - 01** | **Isotype - 02** | **Isotype - 03** | **Isotype - 04** | **Isotype - 05** | **Isotype - 06** | **Isotype - 07** | **Isotype - 08** |
|---|---|---|---|---|---|---|---|---|
| **Ramachandran plot** |  |  |  |  |  |  |  |  |
| **Most favoured regions** | 81.6 | 81.9 | 79.6 | 81.1 | 80.5 | 80.8 | 80.1 | 80.1 |
| **Additional allowed regions** | 16.5 | 16.2 | 18.2 | 17.0 | 17.6 | 16.5 | 17.2 | 17.8 |
| **Generously allowed regions** | 1.1 | 0.8 | 1.1 | 0.8 | 0.8 | 1.9 | 1.9 | 1.3 |
| **Disallowed regions** | 0.8 | 1.1 | 1.1 | 1.1 | 1.1 | 0.8 | 0.8 | 0.8 |
| **Verify 3D** |  |  |  |  |  |  |  |  |
| **Residues 3D-1D score** | 92.96 | 92.72 | 95.54 | 93.66 | 96.01 | 95.31 | 94.58 | 94.13 |
| **ProSA** |  |  |  |  |  |  |  |  |
| **Z-Score** | -9.58 | -9.62 | -9.79 | -9.72 | -9.90 | -9.53 | -9.34 | -9.93 |
| **ERRAT** |  |  |  |  |  |  |  |  |
| **Overall quality factor** | 85.542 | 86.232 | 85.885 | 84.300 | 85.612 | 85.301 | 82.452 | 84.819 |

### 3.3. Structural analysis of anti-apoptotic proteins

Conservation in the folding patterns of three-dimensional structures of anti-apoptotic proteins were observed by superimposition of BCL-2, MCL-1 and BCL-XL proteins (**Fig. 3**). Nevertheless, considerable sequence variations were observed in BH3 mimetics binding domain. In BCL-2 protein, PHE63, TYR67, ASP70, PHE71, MET74, GLN77, VAL92, GLU95, LEU96, ASP99, ARG105, VAL107, ALA108, PHE109, PHE110, GLU111, PHE112 and VAL115 were observed in the binding domain. MCL-1 possess HIS224, ALA227, PHE228, GLY230, MET231, LEU235, VAL249, MET250, VAL253, PHE254, SER255, ARG263, THR266, LEU267 and PHE270 residues in the binding pocket. Similarly, in BCL-XL, PHE97, TYR101, ARG103, ALA104, PHE105, ASP107, LEU108, GLN111, LEU112, VAL126, GLU129, LEU130, PHE131, ARG132, ASP133, GLY134, ASN136, GLY138, ARG139 and ALA142 residues were observed.

**Fig. 3.**
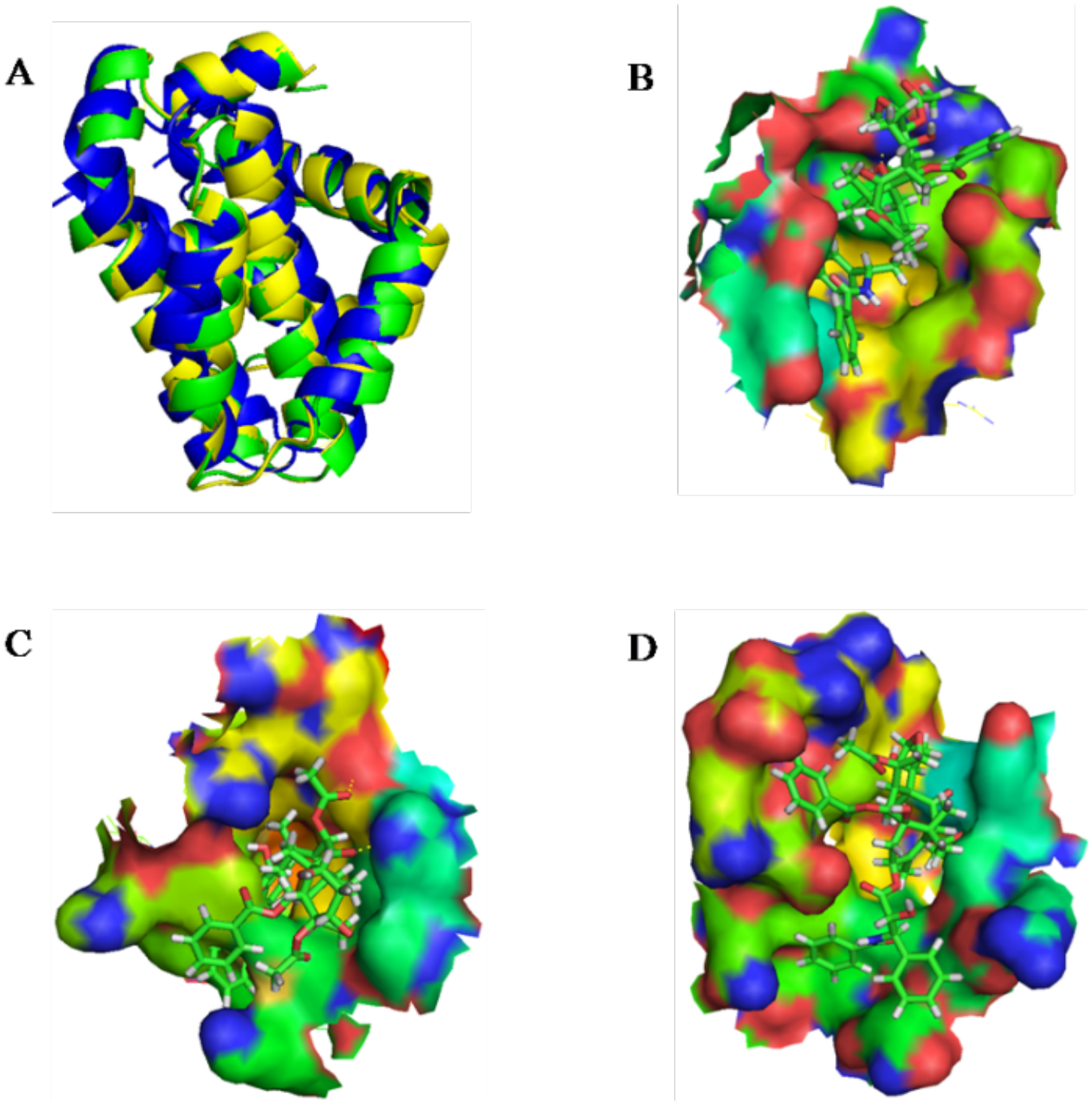
(A) Superimposed three-dimensional structure of BCL-2, MCL-1 and BCL-XL. Schematic representation of paclitaxel binding pocket in (B) BCL-2, (C) MCL-1 and (D) BCL-XL.

### 3.4. Molecular Docking

The energy minimized 254 taxanes were docked into β-tubulin isotypes and anti-apoptotic proteins. The ligand poses were ranked using GoldScore and ChemScore methods (**Supplementary Table S2**). The results reveal that each taxane possessed different specificity against target proteins. The higher C_score_ correspond to the higher binding affinities documented through both the methods. According to the docking results, most of the taxanes possess, higher binding affinity against the target proteins compared than the clinically approved drug paclitaxel. About 65% of the ligands investigated showed greater binding affinity than paclitaxel towards βII, whereas in βVII, only 18% of ligands exhibited better binding affinity than paclitaxel. In case of antiapoptotic proteins, 65%, 76% and 44% of ligands showed better binding affinity than paclitaxel in BCL-2, MCL-1 and BCL-XL respectively (**Fig. 4**).

**Fig. 4.**
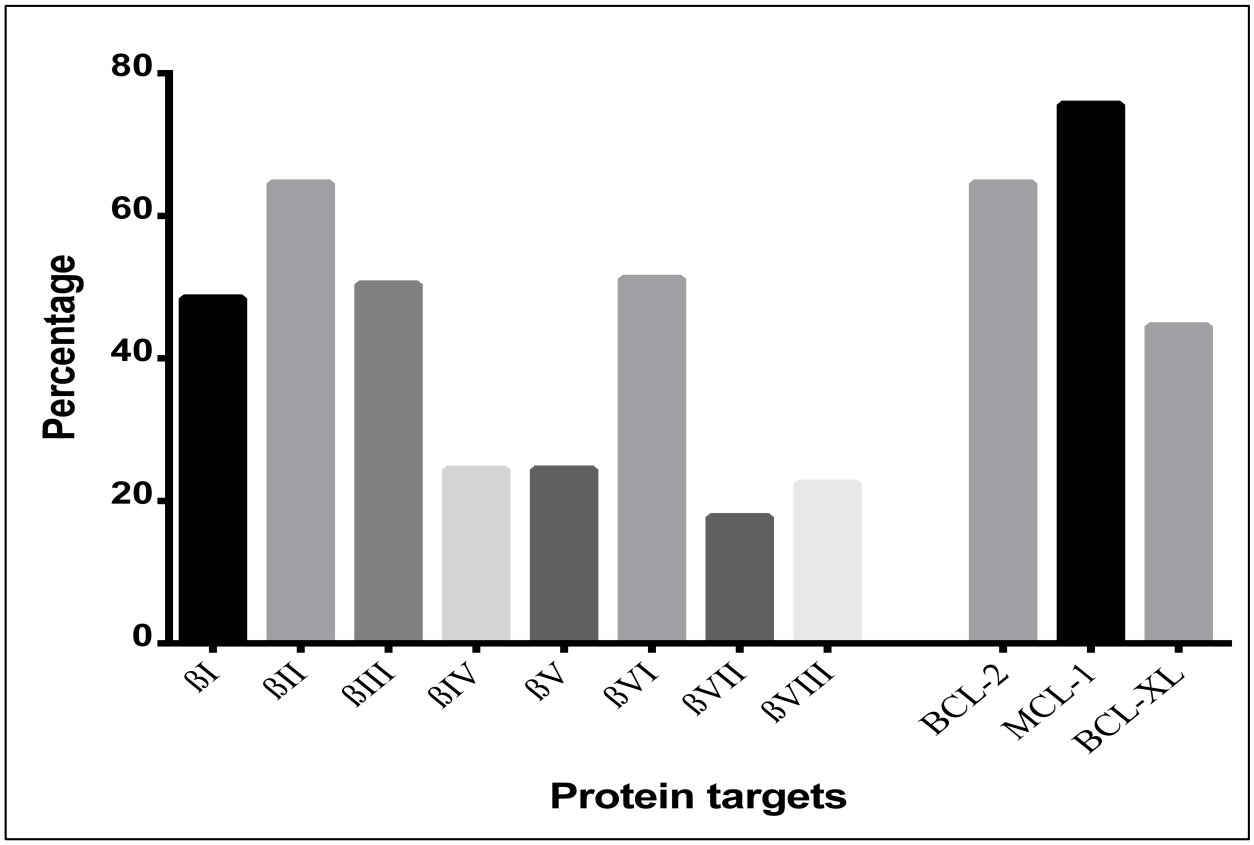
Percentage of ligands possessing better binding affinities than the paclitaxel to both β-tubulin isotypes and anti-apoptotic proteins.

Identifying the lead molecules with better binding affinity to βIII tubulin isotype is important to develop antimitotics against paclitaxel resistant cancers. Among the taxanes employed in this study 127 showed maximum C_score_ against the β-tubulin isotypes. About 105 ligands showed better affinity to βII, while the other isotypes such as βIII (5), βIV (1), βV (1), βVI (2), βVII (3) and βVIII (6) had fewer ligands exhibiting better affinities. Based on the C_score,_ lead dugs exhibiting higher specificity against βIII tubulin isotypes compared than other isotypes were shortlisted and represented in **Table 2** and **Fig. 5**.

**Fig. 5.**
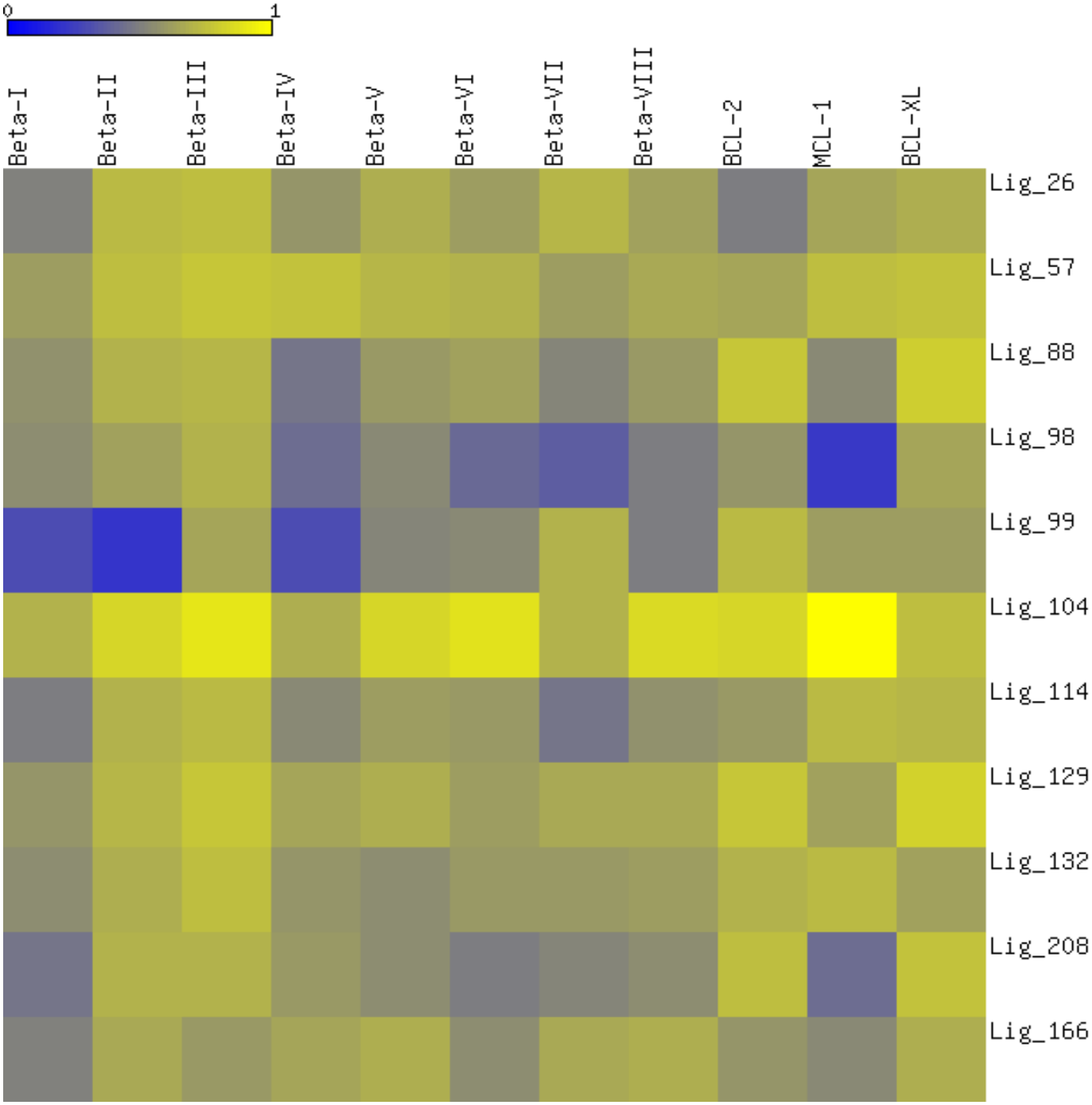
Heat map depicts the C_score_ of lead taxanes showing better affinity to βIII tubulin than paclitaxel (Lig_166). The yellow colour depicts maximum C_score_ while blue represents the minimum C_score_.

**Table 2.** Summarizes the C_score_ of lead taxanes showing better affinity to βIII tubulin than paclitaxel (Lig_166).

| **Ligand No.** | **β-tubulin isotypes** |  |  |  |  |  |  |  | **Anti-apoptotic proteins** |  |  |
|  | **βI** | **βII** | **βIII** | **βIV** | **βV** | **βVI** | **βVII** | **βVIII** | **BCL-2** | **MCL-1** | **BCL-XL** |
|---|---|---|---|---|---|---|---|---|---|---|---|
| 26 | 0.5114 | 0.7213 | 0.7400 | 0.5891 | 0.6872 | 0.6190 | 0.7079 | 0.6282 | 0.4977 | 0.6546 | 0.6844 |
| 57 | 0.6116 | 0.7494 | 0.7715 | 0.7615 | 0.7035 | 0.6933 | 0.6136 | 0.6683 | 0.6489 | 0.7389 | 0.7523 |
| 88 | 0.5676 | 0.7014 | 0.7058 | 0.4571 | 0.6001 | 0.6278 | 0.5209 | 0.6003 | 0.7758 | 0.5329 | 0.8045 |
| 98 | 0.5538 | 0.6304 | 0.6897 | 0.4252 | 0.5331 | 0.4150 | 0.3643 | 0.4974 | 0.5914 | 0.2285 | 0.6517 |
| 99 | 0.3019 | 0.2045 | 0.6538 | 0.3107 | 0.5204 | 0.5366 | 0.6880 | 0.4873 | 0.7331 | 0.6103 | 0.6182 |
| 104 | 0.6888 | 0.8290 | 0.9009 | 0.6751 | 0.8312 | 0.8790 | 0.6941 | 0.8496 | 0.8403 | 1.0000 | 0.7411 |
| 114 | 0.4845 | 0.6894 | 0.7319 | 0.5421 | 0.6221 | 0.5955 | 0.4629 | 0.5683 | 0.5998 | 0.7201 | 0.7103 |
| 129 | 0.5885 | 0.7037 | 0.7676 | 0.6435 | 0.6850 | 0.6154 | 0.6596 | 0.6597 | 0.7756 | 0.6259 | 0.8263 |
| 132 | 0.5516 | 0.6838 | 0.7428 | 0.5786 | 0.5613 | 0.6081 | 0.5944 | 0.6171 | 0.6974 | 0.7236 | 0.6253 |
| 166 | 0.5123 | 0.6707 | 0.5954 | 0.6411 | 0.6767 | 0.5599 | 0.6624 | 0.6746 | 0.5840 | 0.5401 | 0.6828 |
| 208 | 0.4664 | 0.6936 | 0.6955 | 0.5960 | 0.5615 | 0.4880 | 0.5241 | 0.5611 | 0.7359 | 0.4248 | 0.7516 |

Modulating the anti-apoptotic function is vital for inducing apoptotic death of cancer cells. Among the 254 taxanes investigated, 26, 39 and 62 ligands possessed maximum C_score_ against the BCL-2, MCL-1 and BCL-XL respectively. Sensitivity of anti-apoptotic proteins against the 6 lead molecules were catalogued in **Table 3** and they were represented in heat map with the colouring pattern of blue to yellow to denote the minimum to maximum sensitivity of target proteins (**Fig. 6**).

**Fig. 6.**
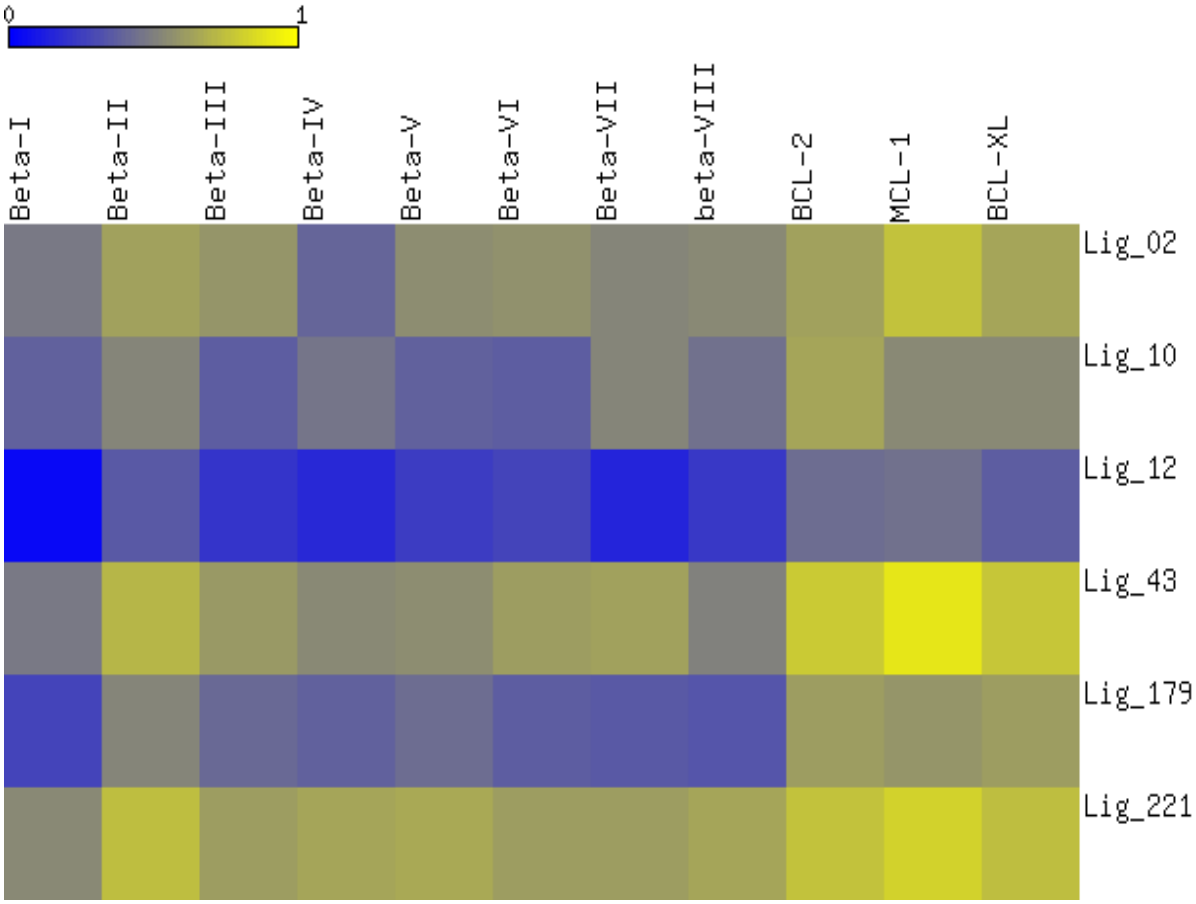
Heat map depicts the C_score_ of lead taxanes showing better affinity to anti-apoptotic proteins. The yellow colour depicts maximum C_score_ while blue represents the minimum C_score_.

**Table 3.** Summarizes the C_score_ of lead taxanes showing better affinity to anti-apoptotic proteins.

| **Ligand No.** | **β-tubulin isotypes** |  |  |  |  |  |  |  | **Anti-apoptotic proteins** |  |  |
|  | **βI** | **βII** | **βIII** | **βIV** | **βV** | **βVI** | **βVII** | **βVIII** | **BCL-2** | **MCL-1** | **BCL-XL** |
|---|---|---|---|---|---|---|---|---|---|---|---|
| 02 | 0.4760 | 0.6301 | 0.5868 | 0.4035 | 0.5491 | 0.5754 | 0.5200 | 0.5364 | 0.6309 | 0.7528 | 0.6444 |
| 10 | 0.3829 | 0.5217 | 0.3609 | 0.4592 | 0.3753 | 0.3647 | 0.5310 | 0.4486 | 0.6438 | 0.5414 | 0.5435 |
| 12 | 0.0428 | 0.3557 | 0.2103 | 0.1670 | 0.2453 | 0.2801 | 0.1489 | 0.2277 | 0.4337 | 0.4459 | 0.3680 |
| 43 | 0.4695 | 0.7075 | 0.6022 | 0.5339 | 0.5499 | 0.6227 | 0.6351 | 0.5142 | 0.7861 | 0.9036 | 0.7734 |
| 179 | 0.2786 | 0.5265 | 0.4215 | 0.3776 | 0.4334 | 0.3664 | 0.3533 | 0.3394 | 0.6142 | 0.5895 | 0.6210 |
| 221 | 0.5419 | 0.7488 | 0.6158 | 0.6501 | 0.6654 | 0.6209 | 0.6109 | 0.6464 | 0.7503 | 0.8179 | 0.7495 |

Among the 10 lead molecules shortlisted with higher affinity to βIII tubulin isotype, Lig_88, Lig_99, Lig_104, Lig_129 and Lig_208 were found to possess maximum affinity to both βIII tubulin isotypes and anti-apoptotic proteins. They exert dual function of arresting cell cycle and inducing apoptosis.

In addition, the 6 lead molecules which possess high anti-apoptotic potential and lesser affinity to β tubulin isotypes was taken up further analysis. They include Lig_10 which possessed higher affinity against BCL-2; Lig_02, Lig_12, Lig_43, Lig_221, which exhibited higher affinity to MCL-1 and Lig_179 showing maximum affinity to BCL-XL. Hence binding interactions of 11 lead molecules were analysed by documenting the H-bonding, hydrobhobic interactions and salt bridges formation.

### 3.5. Binding Interactions analysis

The interactions of lead compounds with active site residues of βIII tubulin isotype active sites were depicted in **Fig. 7**. Interactions of βIII tubulin with Lig_88 resulted in four hydrogen bonds and Lig_99 resulted in six hydrogen bonds. Similarly, Lig_104 resulted in four hydrogen bonds, Lig_129 exhibited five hydrogen bonds and Lig_208 resulted in three hydrogens bonds. Details of hydrogen bonding, hydrophobic interaction and salt bridges formed were catalogued and presented in **Table 4**. Commonly interacting residues of βIII tubulin were deduced from the **Table 4**, which includes GLU22, VAL23, ASP26, GLU27, LEU215, PHE270, THR274, ARG276, HIS227, ARG318 and PRO358.

**Fig. 7.**
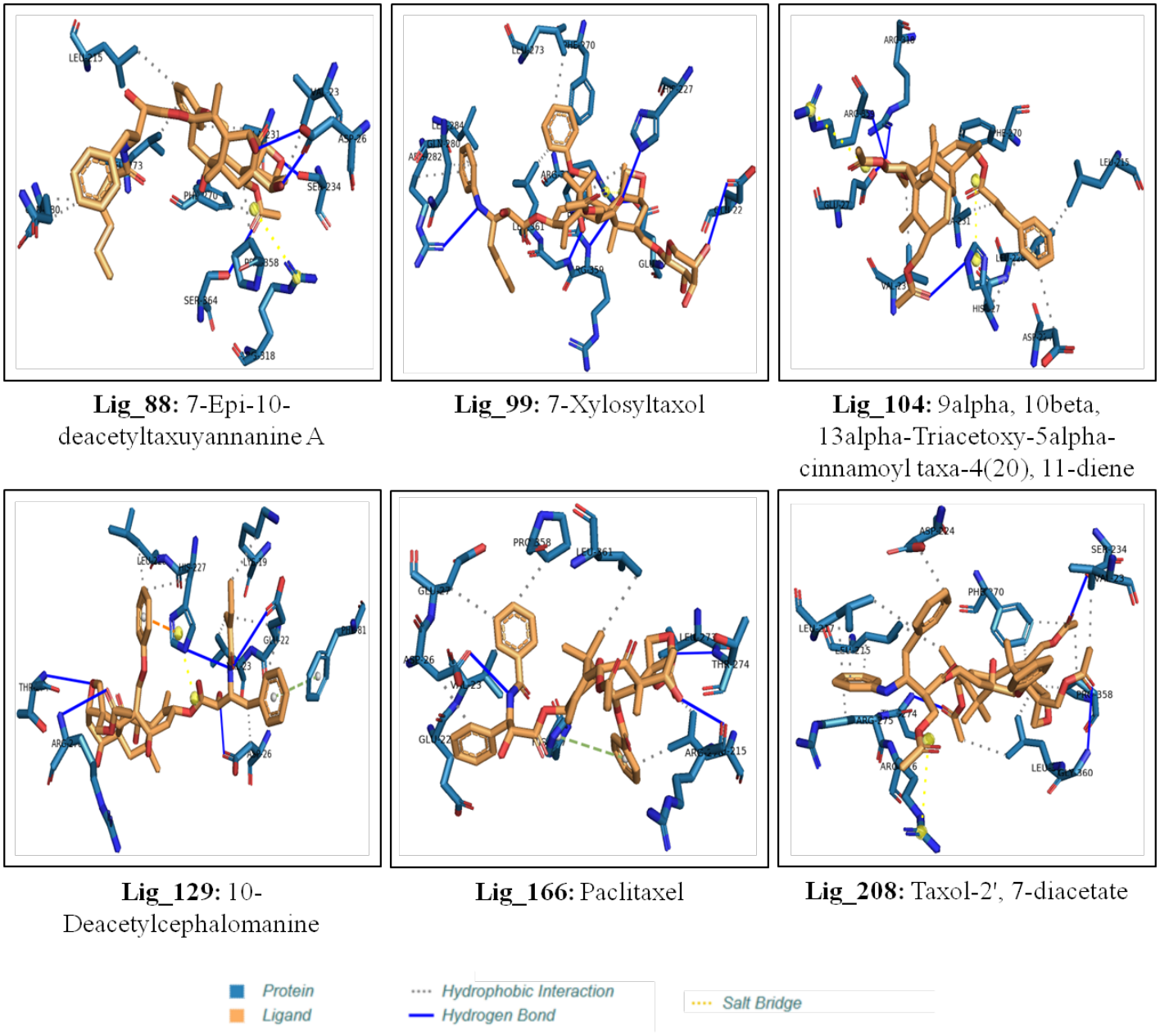
Interacting residues against βIII tubulin isotype.

**Table 4.** Docking interactions of the lead taxanes tested in βIII tubulin isotype binding site.

| **Ligand** | **Number of bands**<br>(Hydrigen : Hydrophobic : Salt bridges) | **Interacting residues** |  |  |
|  |  | **Hydrogen** | **Hydrophobic** | **Salt bridges** |
|---|---|---|---|---|
| Lig_88 | 4-8-1 | ASP26; SER234; SER364 | VAL23; LEU215; ALA231; PHE270; LEU273; GLN280; PRO358 | ARG318 |
| Lig_99 | 6-7-1 | GLU22; GLU27; HIS227; ARG282; ARG359; GLY360 | PHE270; LEU273; GLN280; ARG282; LEU284; PRO358; LEU361 | ARG318 |
| Lig_104 | 4-7-2 | GLU27; HIS227; ARG318; ARG359 | VAL23; LEU215; ASP224; HIS227; LEU228; ALA231; PHE270 | HIS227; ARG359 |
| Lig_129 | 5-7-1 | GLU22; ASP26; HIS227; THR274; ARG276 | LYS19; GLU22; VAL23; ASP26; HIS227; LEU228 | HIS227 |
| Lig_166 | 3-9-0 | ASP26; THR274; ARG276 | GLU22; VAL23; ASP26; GLU27; LEU215; LEU273; PRO358; LEU361 | - |
| Lig_208 | 3-14-1 | SER234; THR274; GLY360 | VAL23; LEU215; LEU217; ASP224; PHE270; ARG275; PRO358; LEU361 | ARG276 |

Similarly, the binding interactions formed between the lead compounds and BCL-2 active sites were catalogued in **Table 5** and graphically depicted in **Fig. 8**. The interactions predominantly resulted in hydrogen bonds and hydrophobic interactions and no salt bridges were formed. Commonly interacting residues of BCL-2 were deduced from the **Table 5**, which includes GLN77, PHE63 and LEU96.

**Fig. 8.**
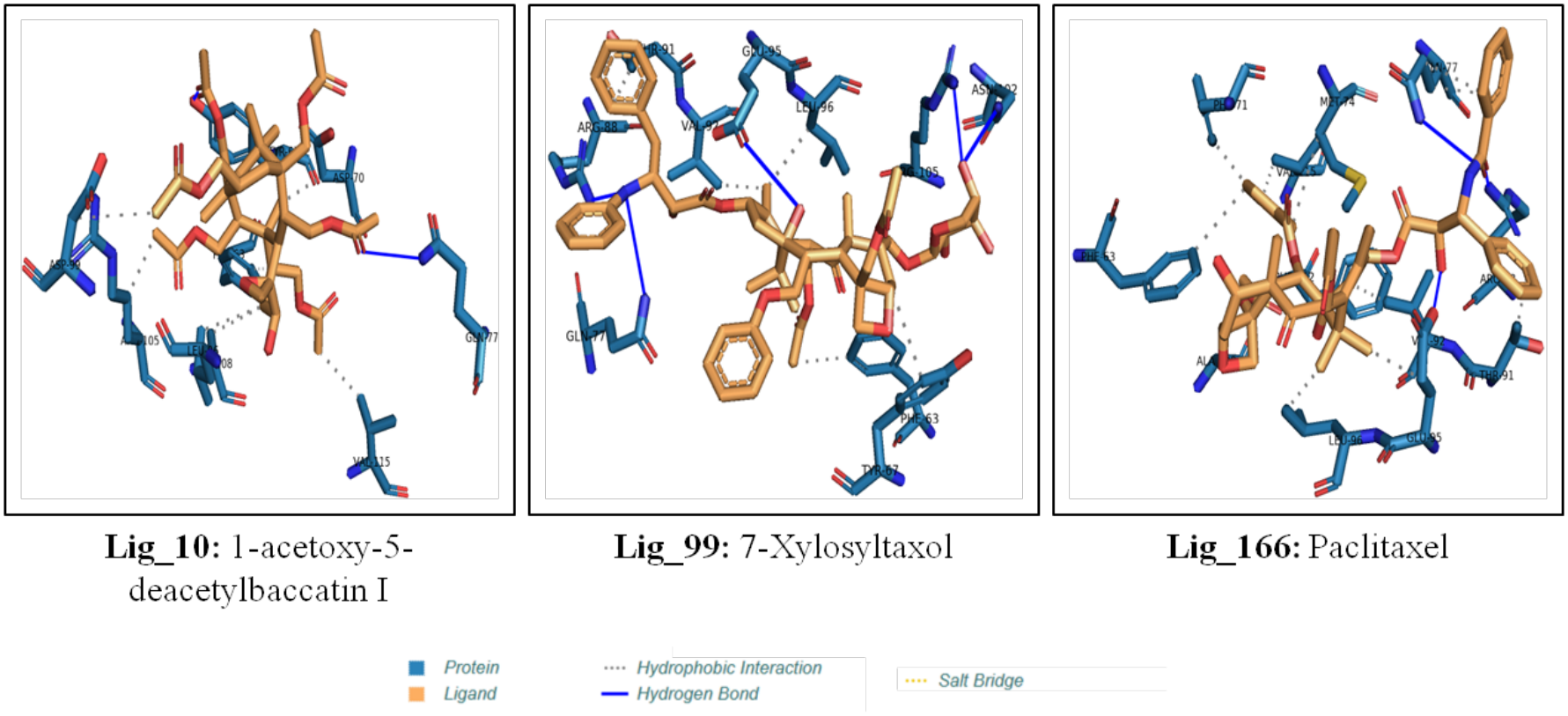
Interacting residues against BCL-2.

**Table 5.** Docking interactions of the lead taxanes tested in BCL-2 binding site.

| **Ligand** | **Number of bands**<br>(Hydrigen : Hydrophobic : Salt bridges) | **Interacting residues** |  |  |
|  |  | **Hydrogen** | **Hydrophobic** | **Salt bridges** |
|---|---|---|---|---|
| Lig_10 | 2-7-0 | TYR67; GLN77 | PHE63; ASP70; LEU96; ASP99; ARG105; ALA108; VAL115 | - |
| Lig_99 | 5-5-0 | GLN77; ARG88; GLU95; ASN102; ARG105 | PHE63; TYR67; THR91; VAL92; LEU96 | - |
| Lig_166 | 3-12-0 | 77GLN; 88ARG; 95GLU | PHE63; PHE71; MET74; GLN77; THR91; VAL92; GLU95; LEU96; ALA108; PHE112; VAL115 | - |

In case of MCL-1 protein, binding interactions with lead molecules were catalogued in **Table 6** and graphically represented in **Fig. 9**. Notably, Lig_43, Lig_104 and Lig_221 did not form any hydrogen bonds despite the higher C_score_ and more hydrophobic interactions were documented in all the lead molecules. Commonly interacting residues of MCL-1 includes ALA227, PHE228, MET231, LEU246, VAL253, ARG263, THR266, LEU267 and PHE270.

**Fig. 9.**
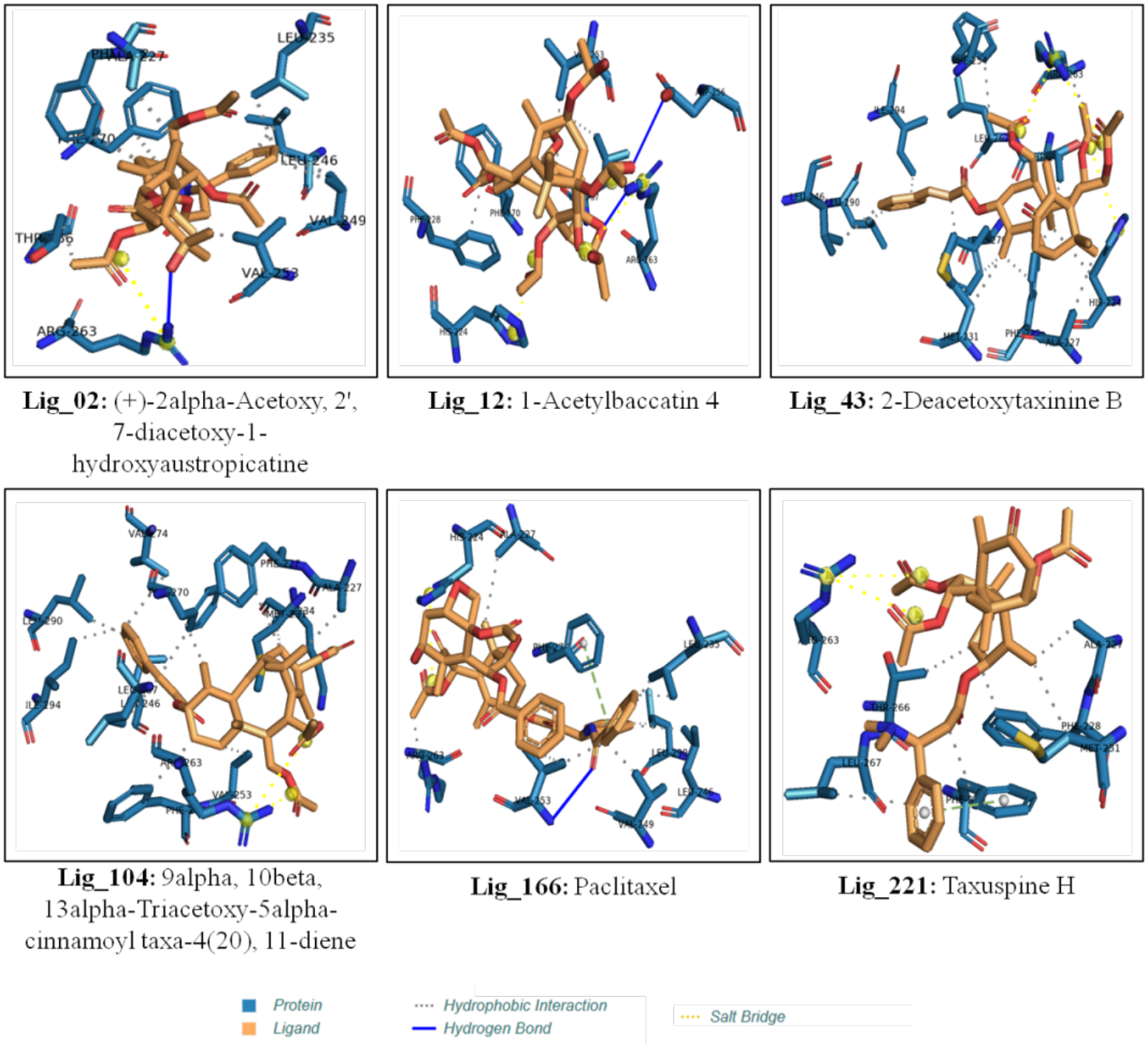
Interacting residues against MCL-1.

**Table 6.**
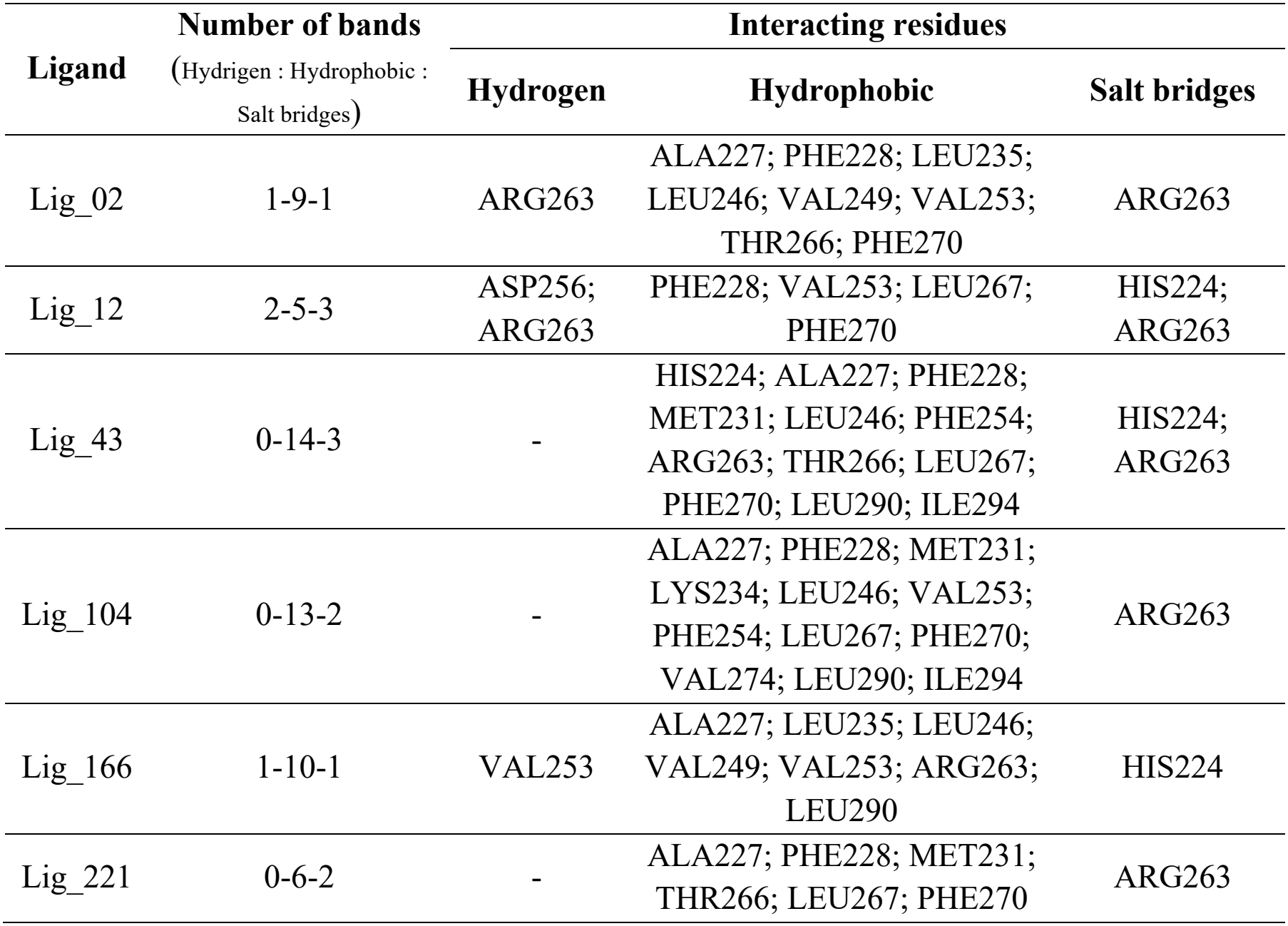
Docking interactions of the lead taxanes tested in MCL-1 binding site.

| **Ligand** | **Number of bands**<br>(Hydrigen : Hydrophobic : Salt bridges) | **Interacting residues** |  |  |
|  |  | **Hydrogen** | **Hydrophobic** | **Salt bridges** |
|---|---|---|---|---|
| Lig_02 | 1-9-1 | ARG263 | ALA227; PHE228; LEU235; LEU246; VAL249; VAL253; THR266; PHE270 | ARG263 |
| Lig_12 | 2-5-3 | ASP256; ARG263 | PHE228; VAL253; LEU267; PHE270 | HIS224; ARG263 |
| Lig_43 | 0-14-3 | - | HIS224; ALA227; PHE228; MET231; LEU246; PHE254; ARG263; THR266; LEU267; PHE270; LEU290; ILE294 | HIS224; ARG263 |
| Lig_104 | 0-13-2 | - | ALA227; PHE228; MET231; LYS234; LEU246; VAL253; PHE254; LEU267; PHE270; VAL274; LEU290; ILE294 | ARG263 |
| Lig_166 | 1-10-1 | VAL253 | ALA227; LEU235; LEU246; VAL249; VAL253; ARG263; LEU290 | HIS224 |
| Lig_221 | 0-6-2 | - | ALA227; PHE228; MET231; THR266; LEU267; PHE270 | ARG263 |

Likewise in the case BCL-XL, binding interactions with lead molecules were catalogued in **Table 7** and graphically represented in **Fig. 10**. The interactions predominantly resulted in hydrogen bonds and hydrophobic interactions and no salt bridges were formed. Commonly interacting residues of BCL-XL includes PHE97, ALA104, LEU 108, VAL126, GLU129 and PHE146.

**Fig. 10.**
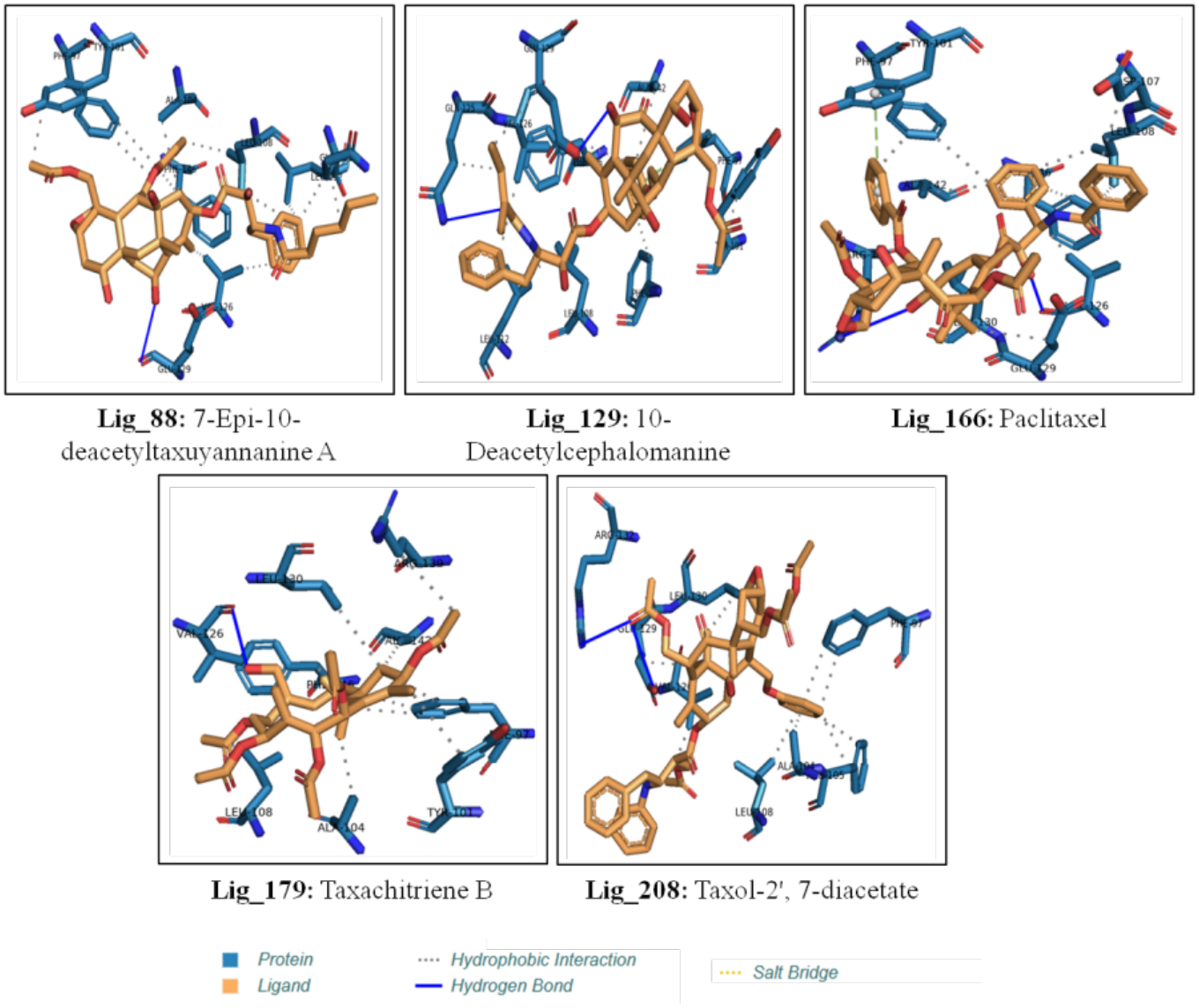
Interacting residues against BCL-XL.

**Table 7.** Docking interactions of the lead taxanes tested in BCL-XL binding site.

| **Ligand** | **Number of bands**<br>(Hydrigen : Hydrophobic : Salt bridges) | **Interacting residues** |  |  |
|  |  | **Hydrogen** | **Hydrophobic** | **Salt bridges** |
|---|---|---|---|---|
| Lig_88 | 1-12-0 | GLU129 | PHE97; TYR101; ALA104; LEU108; GLN111; LEU112; VAL126; PHE146 | - |
| Lig_129 | 2-10-0 | GLN125; GLU129 | TYR101; PHE105; LEU108; LEU112; GLN125; VAL126; GLU129; ALA142; PHE146 | - |
| Lig_166 | 2-11-0 | VAL126; ARG139 | PHE97; ASP107; LEU108; VAL126; GLU129; LEU130; ALA142; PHE146 | - |
| Lig_179 | 1-10-0 | VAL126 | PHE97; TYR101; ALA104; LEU108; LEU130; ARG139; ALA142; PHE146 | - |
| Lig_208 | 2-9-0 | GLU129; ARG132 | PHE97; ALA104; PHE105; LEU108; VAL126; GLU129; LEU130 | - |

### 3.6. Drug-like property

The molecular properties of the lead taxanes were determined and presented in **Table 8**. The lead molecules were highly lipophilic in nature, and it is evident from the cLogP scores ranging 1.03 to 6.89. In general, higher lipophilic lead molecules are observed to exhibit low solubility potential, which were evident from the solubility scores ranging -3.7 to -7.79. All the lead molecules possessed more than 8 hydrogen bond acceptors (nON) with strong correlations between the hydrophilic tendency to the total number of hydrogen bond acceptor and donors. Lig_43, Lig_104 and Lig_221 possessed ≤ 10 hydrogen bonds which is ideally acceptable for lead molecules, while all other molecules, including the therapeutic drug paclitaxel possessed higher hydrogen bond acceptors. The potential hydrogen bond donors (nOHNH) in the lead molecules ranged 0 to 6. Lig_43, Lig_104 and Lig_221 possessed 0 hydrogen acceptors, while Lig_99 possessed 6 hydrogen bond acceptors, which is a marked deviation from ideally acceptable number (≤ 5). The numbers of rotatable bonds in each of the lead molecules were observed to be ≥10, which suggest them to be less favourable for oral administration. Similarly the molecular weights of lead molecules were observed to be ≥500. In total, seven ligands show 2 violations of rule of five and were comparable to that of paclitaxel. One ligand (Lig_221 showed one violation, while Lig_02 and Lig_10 exhibited 3 violations, whereas Lig_99 showed 4 violations. The drug likeness estimates of the lead molecules suggests that Lig_129 and Lig_208 to have better scores than the Lig_166 (paclitaxel).

**Table 8.** Molecular properties of taxanes and analogues.

| **Properties** | **Lig_02** | **Lig_10** | **Lig_12** | **Lig_43** | **Lig_88** | **Lig_99** | **Lig_104** | **Lig_129** | **Lig_166** | **Lig_179** | **Lig_208** | **Lig_221** |
|---|---|---|---|---|---|---|---|---|---|---|---|---|
| cLogP | 4.37 | 3.04 | 1.03 | 6.18 | 3.73 | 3.73 | 6.89 | 3.18 | 3.19 | 4.22 | 6.25 | 4.25 |
| TPSA | 154.99 | 190.59 | 206.00 | 122.29 | 198.16 | 246.09 | 105.22 | 198.16 | 221.31 | 178.06 | 199.32 | 125.53 |
| natoms | 52 | 52 | 51 | 47 | 58 | 72 | 46 | 57 | 62 | 45 | 70 | 47 |
| MW | 725.88 | 736.85 | 730.85 | 648.79 | 803.95 | 1000.15 | 634.81 | 787.90 | 853.92 | 636.69 | 966.13 | 651.80 |
| nON | 12 | 14 | 15 | 9 | 13 | 17 | 8 | 13 | 15 | 13 | 15 | 10 |
| nOHNH | 1 | 1 | 4 | 0 | 5 | 6 | 0 | 5 | 4 | 1 | 2 | 0 |
| nviolations | 3 | 3 | 2 | 2 | 2 | 4 | 2 | 2 | 2 | 2 | 3 | 1 |
| nrotb | 16 | 18 | 17 | 13 | 17 | 20 | 13 | 14 | 14 | 13 | 23 | 12 |
| Volume | 684.23 | 682.13 | 675.45 | 615.65 | 736.71 | 909.92 | 613.47 | 713.48 | 756.60 | 582.51 | 892.47 | 612.11 |
| Solubility | -4.89 | -4.37 | -3.7 | -6.14 | -6.07 | -6.74 | -6.49 | -5.43 | -6.29 | -4.32 | -7.79 | -5.13 |
| Druglikeness | -0.99 | -1.35 | -0.65 | -5.55 | -7.45 | -3.75 | -6.9 | 1.46 | 0.19 | -0.53 | 1.9 | -1.59 |
| Drug-score | 0.21 | 0.05 | 0.19 | 0.07 | 0.09 | 0.13 | 0.06 | 0.18 | 0.22 | 0.17 | 0.09 | 0.21 |

Activity of all the lead taxanes were vigorously analysed based on six criteria of known successful drug activity, which includes, GPCR ligand, Ion channel modulator, Kinase inhibitor, Nuclear receptor ligand, Protease inhibitor and Enzyme inhibitor. The results for all the lead compounds were presented in **Table 9**.

**Table 9.** Drug likeness score of the lead ligands determined based on bioactivity.

| **Properties** | **Lig_02** | **Lig_10** | **Lig_12** | **Lig_43** | **Lig_88** | **Lig_99** | **Lig_104** | **Lig_129** | **Lig_166** | **Lig_179** | **Lig_208** | **Lig_221** |
|---|---|---|---|---|---|---|---|---|---|---|---|---|
| GPCR ligand | -0.82 | -0.81 | -0.63 | -0.35 | -1.69 | -3.63 | -0.22 | -1.49 | -2.67 | -0.07 | -3.58 | -0.34 |
| Ion channel modulator | -1.72 | -1.73 | -1.49 | -1.04 | -2.98 | -3.75 | -0.82 | -2.81 | -3.43 | -0.65 | -3.72 | -1.03 |
| Kinase inhibitor | -1.57 | -1.55 | -1.35 | -0.97 | -2.89 | -3.78 | -0.69 | -2.65 | -3.51 | -0.50 | -3.74 | -0.97 |
| Nuclear receptor ligand | -1.17 | -1.14 | -1.06 | -0.37 | -2.43 | -3.73 | -0.17 | -2.19 | -3.12 | -0.02 | -3.66 | -0.59 |
| Protease inhibitor | -0.55 | -0.33 | -0.28 | -0.14 | -1.00 | -3.46 | -0.12 | -0.88 | -2.00 | 0.08 | -3.33 | -0.20 |
| Enzyme inhibitor | -1.08 | -1.08 | -0.79 | -0.39 | -2.03 | -3.63 | -0.23 | -1.77 | -2.87 | 0.09 | -3.62 | -0.52 |

Drug likeness scores of the Lig_166 (paclitaxel) was computed as -2.67 and the lead taxanes ranged -0.07 to -3.63 towards GPCR ligand. In case of Ion channel modulator, drug likeness score was estimated as -3.43 Lig_166 (paclitaxel) and the lead taxanes ranged -0.82 to -3.75. Similarly, the drug likeness scores of the lead taxanes catalogued towards Kinase inhibitor, Nuclear receptor ligand, Protease inhibitor and Enzyme inhibitor were found to vary on comparison with the paclitaxel.

## 4. Discussion

Targeting the microtubules and apoptotic pathways in cancer cells has been widely utilized strategy in developing new cancer therapeutics. Taxanes (Paclitaxel, Docetaxel, Taxotere and others), clinically approved therapeutics for cancer treatments, exhibit mitotic arrest by binding to the microtubules and stabilizing them, thereby hindering the progression of cell cycle (Checchi *et al*., 2003). Accumulation of DNA aberrations and stress signals in the mitotic arrested cells destine them to apoptotic pathway. Taxanes also induces apoptosis by abrogating the function of an anti-apoptotic protein BCL-2 upon binding to it, which leads to activation of caspase cascades and subsequently cell death (Beck *et al*., 2000; Orth *et al*., 2012). As with all chemotherapeutic treatments, the development of drug resistance to paclitaxel has been a major clinical problem. Among the various causes reported (Beck *et al*., 2000; Banerjee, 2002; Orr *et al*., 2003; Blade *et al*., 1999; Kavallaris, 2010; Natarajan and Senapati, 2012; Parker *et al*., 2014), variation in the expression of β-tubulin isotypes has been documented predominantly. Burkhart *et al*. (2001) reported unique tissue specific expression patterns of β-tubulin isotypes ranging from highly specific expression (classes III, IVa and VI) to constitutive expression (classes I and IVb). Higher levels of both βII and βIII isotypes were documented in human tumors (Huzil *et al*., 2007). Increased expression of βIII tubulin isotype contributes to development of the drug resistance in most of the cancers investigated (Orr *et al*., 2003; Parker *et al*., 2014; Sève *et al*., 2007). Designing or screening of effective new lead molecules in treatment of the paclitaxel resistant cancers mandates evaluation of its efficacy against the different β-tubulin isotypes, especially βIII.

In the present study, three-dimensional structures of eight β-tubulin isotypes were homology modelled to investigate the binding interactions of 254 taxanes of natural origin. Predicted structures were validated through Ramachandran plot, Z-score, 3D verify and ERRAT analyses. These validation methods are widely employed to test the correctness of the folding patterns in the predicted structure (Garba *et al*., 2018), which are central for docking studies. The sequence variations among the eight β-tubulin isotypes was evident from the identity scores and its manifestation in the ligand binding pockets, accounts for the difference in the binding affinity of the protein and the ligand. The protein and ligands were docked by GoldScore and chemScore methods and the binding interactions such as hydrogen bonding, hydrophobic interactions and salt bridges were catalogued. These interactions were widely documented to confirm the structural stability (Babu, 2003).

Taxanes were docked into the paclitaxel binding pocket of β-tubulin isotypes. The order of isotype sensitivity to paclitaxel was observed to be βII>βIV>βIII, which explains the less effectiveness of paclitaxel against tumors and resistant cells expressing higher levels of βIII isotypes. Banerjee (2002) reported higher levels of βIII isotypes in paclitaxel resistant MCF7 cell lines. Similarly, Albrethsen *et al*., (2013) has observed low levels of βIII in Hey cells and an increase of βIII isotypes by 8- and 15-fold in cells developing resistance agaisnt EpoB8 and Ixab80, respectively. The result of this study corroborates well with the previous experimental findings about βIII tubulin, which may be a better target to design antimitotic agents. In this study ten lead taxanes (Lig_26, Lig_57, Lig_88, Lig_98, Lig_99, Lig_104, Lig_114, Lig_129, Lig_132, Lig_208) with better binding affinities to βIII isotypes were shortlisted. Several lead taxanes exhibiting better binding affinities than paclitaxel against the different β-tubulin isotypes have been observed in this study, which could be utilized as a lead or combinatorial drug to treat cancer, according to the tissue specific distribution pattern of β-tubulin isotypes.

Beck *et al*. (2000) reported induction of apoptosis upon phosphorylation of BCL-2 by paclitaxel and verified the same in BCL-2 mutant forms. This confirms the BCL-2 as one of the target of paclitaxel. In this study, higher binding affinity of paclitaxel and other taxanes against BCL-2, MCL-1 and BCL-XL were observed. Six lead molecules (Lig_02, Lig_10, Lig_12, Lig_43, Lig_179, Lig_221) showing better binding affinity against anti-apoptotic proteins were shortlisted. Interestingly, these molecules exhibited lower binding affinities against β-tubulin isotypes. They could be potentially used as apoptotic pathway targeting therapeutics.

The potential lead molecules should necessarily satisfy the “drug-likeness” criterion, for its use as therapeutic drug. The bioavailability, affinity, transport, absorption, metabolic stability and toxicity of a compound depend on many factors. The physiochemical properties such as hydrophobicity, lipophilic nature, solubility, hydrogen bonding atoms, molecular size and bond flexibility (Dalafave and Prisco 2010) are few of the contributing factors to discern the drug likeness of lead molecules. Notably, paclitaxel, the most widely used anticancer therapeutic do not satisfy all criterions for drug likeness. In this study, the lead ligands possess similar lipophilic and solubility properties like paclitaxel. Considerable overlap in the bond angle flexibility of ≥ 10 was observed between all the ligands and paclitaxel and suggests them to be not suited for oral administration. Although parameters such as molecular weight, rule of five, hydrogen bond donor – acceptor and bioactivity assays showed considerable variations, they could be possibly improved to suit the drug likeness criterion through drug designing programs.

Based on the results of the docking studies, antimitotic and apoptotic potentials of several taxanes other than paclitaxel, were evidenced. The dual potential of five lead taxanes (7-Epi-10-deacetyltaxuyannanine A; 7-Xylosyltaxol; 9alpha, 10beta, 13alpha-Triacetoxy-5alpha-cinnamoyl taxa-4(20), 11-diene; 10-Deacetylcephalomanine; and Taxol-2’, 7-diacetate) with maximal binding affinities to βIII tubulin isotypes and apoptotic potential of six lead taxanes ((+)-2alpha-Acetoxy, 2’, 7-diacetoxy-1-hydroxyaustropicatine; 1-acetoxy-5-deacetylbaccatin I; 1-Acetylbaccatin 4; 2-Deacetoxytaxinine B; Taxachitriene B; and Taxuspine H) with maximal binding affinities to anti-apoptotic proteins and less binding affinity towards β-tubulins, are promising. Improving the drug likeness property of these metabolites through drug designing programs and experimental validation could lead to development of next generation of taxane therapeutics against paclitaxel resistant. They could be potentially employed in combinatorial treatments along with other chemotherapeutics to treat recalcitrant cancers.

## CRediT authorship contribution statement

**Natesan Sundaresan:** Writing – original draft, Writing – review & editing, Visualization, Validation, Methodology, Investigation, Formal analysis, Data curation, Conceptualization. **Selvendran Subalakshmi Tashina:** Writing – original draft, Validation, Methodology, Formal analysis. **Prabu Manoharan and Konda Mani Saravanan:** Writing – review & editing, Validation, Data curation, Conceptualization. **Amit Kumar Sahu and Enthai Ganeshan Jagan:** Writing – review & editing, Visualization and Validation. **Mohan Pandi:** Writing – review & editing, Supervision, Conceptualization.

## Appendix A. Supplementary material

