## Supplementary material for "Computational evaluation of taxanes specificity against β-tubulin isotypes and anti-apoptotic proteins (BCL-2, BCL-XL and MCL-1)"

**Supplementary Table S1.** Name and their respective number of ligand employed in this study.

| Ligand Number | Ligand Name | Molecular weight | Number of heavy atoms |
| --- | --- | --- | --- |
| **1** | (-)- 2 alpha-Acetoxy-2',7dideacetoxy-1-hydroxy-11(15-1)-abeo austopicatine | 725.876 | 52 |
| **2** | (+)-2alpha-Acetoxy, 2', 7-diacetoxy-1-hydroxyaustropicatine | 767.957 | 52 |
| **3** | Dehydroxy-4-deacetylbaccatin 4 | 626.740 | 44 |
| **4** | 1 beta, 2 alpha, 5 alpha, 9 alpha, 10beta, 13alpha-Hexahydroxytaxa-4(20), 11-diene | 368.470 | 26 |
| **5** | 1 beta-Hydroxy-7, 9-dideacetylbaccatin I | 624.724 | 44 |
| **6** | 1 beta-Hydroxy-10-deacetylbaccatin I | 680.788 | 48 |
| **7** | 1,9alpha-Dihydroxy-2alpha, 9alpha-diacetoxy-5alpha-cinnamoyltaxa-4(20), 11-diene-13-one | 608.728 | 44 |
| **8** | 1,10beta-Dihydroxy-2alpha, 9alpha-diacetoxy-5alpha-cinnamoyltaxa-4(20), 11 diene-13-one | 608.728 | 44 |
| **9** | 1, 13-Diacetoxy-10-deacetylabaccatin III | 656.769 | 47 |
| **10** | 1-acetoxy-5-deacetylbaccatin I | 736.852 | 52 |
| **11** | 1-Acetyl-10-deacetylbaccatin III | 586.634 | 42 |
| **12** | 1-Acetylbaccatin 4 | 730.845 | 51 |
| **13** | 1beta, 5alpha-13 alpha-Trihydroxy-9alpha, 10beta-diacetate-2alpha-benzoate taxa-4(20), 11-diene | 570.723 | 41 |
| **14** | 1beta, 5alpha-Dihydroxy-9alpha, 10beta, 13alpha-triacetate-2alpha-benzoate taxa-4(20), 11-diene | 626.787 | 45 |
| **15** | 1beta, 9alpha-Dihydroxy-4beta, 20-eppoxy-2alpha, 5alpha, 7beta, 10beta, 13alpha-pentacetoxy-tax-11-ene | 680.788 | 48 |
| **16** | 1beta, 13alpha-Dihydroxy-9alpha, 10beta-diacetate-2alpha-benzoate-5alpha-cinnamate taxa-4(20), 11-diene | 700.869 | 51 |
| **17** | 1beta-Acetoxy-5, 7, 10-deacetylbaccatin I | 624.724 | 44 |
| **18** | 1beta-Hydroxy-2, 5, 7, 10-tetradeacetylbaccatin I | 512.596 | 36 |
| **19** | 1beta-Hydroxy-7-deacetylbaccatin I | 680.788 | 48 |
| **20** | 1beta-Hydroxybaccatin I | 652.690 | 46 |
| **21** | 1-Dehydroxybaccatin III | 584.706 | 42 |
| **22** | 1-Dehydroxybaccatin VI | 698.762 | 50 |
| **23** | 1-Dehydroxybacctin 4 | 670.793 | 47 |
| **24** | 1-Dehydroxybacctin 6 | 672.812 | 48 |
| **25** | 1-Hydroxy-2, 7, 9-trideacetylbaccatin I | 568.660 | 40 |
| **26** | 1-Hydroxy-2-deacetyltaxinine J | 738.871 | 53 |
| **27** | 2,9-Dideacetyltaxine II | 595.777 | 43 |
| **28** | 2,10-Dideacetyltaxine II | 595.777 | 43 |
| **29** | 2,10-Di-O-acetyl-5-decinnamoyltaxicin I | 478.582 | 34 |
| **30** | 2alpha -Acetoxy-2'-deacetyl-1-hydroxy-austrospicatine | 856.019 | 61 |
| **31** | 2alpha, 5alpha, 9alpha, 10beta- Triacetoxy-14beta-propanoyl-oxy-4(20), 11-taxadiene | 588.782 | 42 |
| **32** | 2alpha, 5alpha, 9alpha, 10beta, 14beta-(2'-methyl)-propanoyloxy-4(20), 11-taxadiene | 532.718 | 38 |
| **33** | 2alpha, 5alpha, 9alpha, 10beta, 14beta-Pentacetoxytaxa-4(20), 11-diene | 632.791 | 45 |

| | | | |
|---|---|---|---|
| **34** | 2alpha, 5alpha, 9alpha-Trihydroxy-10beta-diacetoxy-taxa-4(20), 11-diene | 464.599 | 33 |
| **35** | 2alpha, 5alpha, 10beta-Triacetoxy-14beta-(2'-methyl)-butanoyloxy-4(20), 11-taxadiene | 616.836 | 44 |
| **36** | 2alpha, 9alpha-Dihydroxy-10beta, 13alpha-Diacetoxy-5alpha-cinnamate taxa-4(20), 11-diene | 594.745 | 43 |
| **37** | 2alpha, 10beta-Dihydroxy-9alpha, 13alpha-Diacetoxy-5alpha-cinnamate taxa-4(20), 11-diene | 594.745 | 43 |
| **38** | 2alpha, 13alpha-Dihydroxy-9alpha, 10beta-diacetoxy-5alpha-cinnamate taxa-4(20), 11-diene | 594.745 | 43 |
| **39** | 2alpha-Acetoxy-7-Deacetoxy-10-debenzoylbrefoliol | 450.616 | 32 |
| **40** | 2alpha-Deacetoxytaxinine J | 706.873 | 51 |
| **41** | 2-Deacetoxy-13-deacetyldecinnamoyl-taxinine J | 520.663 | 37 |
| **42** | 2-Deacetoxydecinnamoyltaxinine J | 576.727 | 41 |
| **43** | 2-Deacetoxytaxinine B | 648.793 | 47 |
| **44** | 2-Deacetyl-5-decinnamoyltaxagifine | 566.644 | 40 |
| **45** | 2-Deacetyl-5-decinnamoyltaxinine | 592.726 | 42 |
| **46** | 2-Deacetyldecinnamoyltaxinine E | 520.636 | 37 |
| **47** | 2-Deacetyltaxin B | 506.592 | 36 |
| **48** | 2-Deacetyltaxine B | 492.565 | 35 |
| **49** | 2-Debenzoyl-2-tigloyl-10-deaccetyl-baccatin III | 522.591 | 37 |
| **50** | 2-Debenzoyl-14beta-benzoyloxy-10-deacetylbaccatin III | 560.640 | 40 |
| **51** | 2'-Desacetoxyaustrospicatin | 751.958 | 54 |
| **52** | 2'-Hydroxy taxine II | 723.904 | 52 |
| **53** | 2-O-Acetyl-5-O-cinnamoyltaxicin I | 552.664 | 40 |
| **54** | 4-Deacetyl-9,10dibenzoyl-9,10-diacetyltaxachinin C | 712.833 | 51 |
| **55** | 4-Deacetyltaxagifine 3 | 634.719 | 45 |
| **56** | 4-Dehydroxybaccatin 4 | 642.739 | 45 |
| **57** | 5alpha-(Cinnamoyl)oxy-7beta-hydroxy-9alpha, 10beta, 13alpha-13alpha-triacetoxytaxa-4(20), 11-diene | 650.809 | 47 |
| **58** | 5alpha, 7beta, 9alpha, 10beta, 13alpha-Pentaacetoxy-2alpha-benzoyloxy-4alpha, 20-dihydroxytax-11-ene | 772.929 | 55 |
| **59** | 5-Cinnamoyl-9,10-diacetyltaxicin I | 608.728 | 44 |
| **60** | 5-Cinnamoyl-9-acetyltaxicin I | 552.664 | 40 |
| **61** | 5-Cinnamoyl-9-acetyltaxicin II | 536.665 | 39 |
| **62** | 5-Cinnamoyl-10-acetylphototaxicin 1 | 554.636 | 40 |
| **63** | 5-Cinnamoyl-10-acetyltaxicin I | 552.664 | 40 |
| **64** | 5-Cinnamoyl-10-acetyltaxicin II | 536.665 | 39 |
| **65** | 5-Cinnamoyltaxicin I Triacetate | 664.792 | 48 |
| **66** | 5-Deacetylbaccatin I | 653.701 | 47 |
| **67** | 5-Deacetyltaxachitriene B | 508.608 | 36 |
| **68** | 5-Decinnamoyl-5-acetyltaxagifine | 678.772 | 48 |
| **69** | 5-Decinnamoyl-11-acetyl-19-hydroxy-taxigifine | 694.771 | 49 |
| **70** | 5-Decinnamoyltaxagifine | 622.708 | 44 |
| **71** | 5-Decinnamoyltaxinine J | 648.790 | 46 |
| **72** | 5-O-(beta-D-Glucopyranosyl)-10beta-benzyltaxacustone | 728.832 | 52 |
| **73** | 7,9,10-Trideacetylabeobaccatin 6 | 586.678 | 42 |
| **74** | 7,9,10-Trideacetylbaccatin 6 | 564.672 | 40 |
| **75** | 7,9,13-Deacetyl abeo baccatin 4 | 514.483 | 37 |
| **76** | 7,9-Deacetylbaccatin IV | 568.616 | 40 |

| | | | |
|---|---|---|---|
| **77** | 7,9-Dideactyltaxayuntin | 586.680 | 42 |
| **78** | 7,13-Dideaceyl-9,10-debenzoyltaxchinin C | 546.613 | 39 |
| **79** | 7, 2'-Desacetoxyaustrospicatin | 679.895 | 49 |
| **80** | 7beta, 9alpha, 10beta, 13alpha, 20-Pentaacetoxy-2alpha-benzoyloxy-4alpha, 5alpha-dihydroxytax-11-ene | 772.929 | 55 |
| **81** | 7beta-Acetoxy-9-acetylspicataxine | 854.047 | 61 |
| **82** | 7beta-Acetoxytaxinine A | 590.710 | 42 |
| **83** | 7-Deacetoxy-10-debenzoylbrefoliol | 436.589 | 31 |
| **84** | 7-Deacetyl-7-benzyolbaccatin 6 | 634.719 | 45 |
| **85** | 7-epi-9,10-Tridacetylbaccatin 6 | 564.672 | 40 |
| **86** | 7-epi-10-Deacetylcephalomannine | 803.946 | 58 |
| **87** | 7-epi-10-Deacetyltaxol | 797.942 | 58 |
| **88** | 7-Epi-10-deacetyltaxuyannanine A | 803.946 | 58 |
| **89** | 7-epi-Cephalomanine | 843.967 | 61 |
| **90** | 7-epi-taxol | 853.918 | 62 |
| **91** | 7-epi-Taxol B | 825.949 | 59 |
| **92** | 7-Epitaxuyannanine A | 860.010 | 62 |
| **93** | 7-O-Acetyltaxine A | 697.822 | 50 |
| **94** | 7-Xylosyl-10-deacetoxybaccatin III | 688.811 | 49 |
| **95** | 7-Xylosyl-10-deacetyltaxol A | 910.023 | 65 |
| **96** | 7-Xylosyl-10-deacetyltaxol B | 916.027 | 65 |
| **97** | 7-Xylosyl-10-deacetyltaxol C | 950.088 | 68 |
| **98** | 7-Xylosyl-10-deacetyltaxol D | 936.105 | 67 |
| **99** | 7-Xylosyltaxol | 1000.148 | 72 |
| **100** | 7-Xylosyltaxol A | 966.087 | 69 |
| **101** | 7-Xylosyltaxol B | 972.091 | 69 |
| **102** | 7-Xylosyltaxol C | 1006.152 | 72 |
| **103** | 9,10-Dideacetyl-9,10-dibenzyolbaccatin 6 | 634.719 | 45 |
| **104** | 9alpha, 10beta, 13alpha-Triacetoxy-5alpha-cinnamoyl taxa-4(20), 11-diene | 634.810 | 46 |
| **105** | 9alpha, 10beta-Diacetyltaxicin I | 478.582 | 34 |
| **106** | 9alpha-Hydroxy-14beta-(2'-methylbutyryl)oxy-2alpha, 5alpha, 10beta-triacetoxytaxa-4(20), 11-diene | 632.835 | 45 |
| **107** | 9beta-H-9-Dihydro-19-acetoxy-10-deacetylbaccatinn 3 | 634.719 | 45 |
| **108** | 9-Deacetyl-9-benzoyl-10-debenzoylbrefoliol | 554.724 | 40 |
| **109** | 9-Deacetylbaccatin VI | 672.724 | 48 |
| **110** | 9-Deacetyltaxine I | 667.840 | 48 |
| **111** | 9-Deactyl-9-benzoyl-10-denzoyltaxichinin A | 626.787 | 45 |
| **112** | 9-Dihydro-13-acetylbaccatin 3 | 620.736 | 44 |
| **113** | 9-Hydroxy-10-deacetylbaccatin III | 560.640 | 40 |
| **114** | 10 beta-Bezoyloxy-1 beta-hydroxy-5 alpha (3'-methylamino-3'phenylpropanoyloxy-7 beta ,9alpha,13 alpha-triacetoxy(15 -1)-abeotaxa 4(20),11-diene | 725.876 | 52 |
| **115** | 10,13-Deacetyl abeobaccatin 4 | 596.670 | 42 |
| **116** | 10,15-epoxy-11(15-1)-abeo-10-dacetylbaccatin 3 | 524.610 | 38 |
| **117** | 10-Benzoyloxy-2,4-diacetoxy-5,20-epoxy-1,7,9,13-tetrahydroxy 11(15-1)-abeotaxane | 847.014 | 62 |
| **118** | 10beta-Bezoyloxy-1beta-hydroxy-5 alpha(3'-dimethylamino-3'phenylpropanoyloxy- | 856.110 | 62 |

| | | | |
|---|---|---|---|
| | 7beta,9alpha,13 alpha-triacetoxy(15 -1)-abeotaxa 4(20),11-diene | | |
| **119** | 10beta-Hydroxy-2alpha, 9alpha, 13alpha-triacetoxy-5alpha-cinnamate taxa-4(20), 11-diene | 650.809 | 47 |
| **120** | 10-beta-Hydroxybutyrate-10-deacetyltaxol A | 687.874 | 50 |
| **121** | 10-beta-Hydroxybutyrate-10-deacetyltaxol B | 853.959 | 61 |
| **122** | 10-dabsk2 | 544.597 | 39 |
| **123** | 10-Deacetyl-10-benzyolbaccatin 6 | 634.719 | 45 |
| **124** | 10-Deacetyl-10-dehydro-7-acetyltaxol A | 817.973 | 59 |
| **125** | 10-Deacetyl-10-oxo-7-epi-taxol | 807.981 | 59 |
| **126** | 10-Deacetyl-10-oxo-7-epi-taxuyannanine A | 830.028 | 60 |
| **127** | 10-Deacetyl-10-oxobaccatin V | 586.678 | 42 |
| **128** | 10-Deacetylbaccatin VI | 672.724 | 48 |
| **129** | 10-Deacetylcephalomanine | 787.903 | 57 |
| **130** | 10-Deacetylcephalomannine-7-xyloside | 950.088 | 68 |
| **131** | 10-Deacetyltaxine I | 667.840 | 48 |
| **132** | 10-Deacetyltaxinine B | 664.792 | 48 |
| **133** | 10-Deacetyltaxol | 811.881 | 59 |
| **134** | 10-Deacetyltaxol-2', 7-diacetate | 910.070 | 66 |
| **135** | 10-Deacetyltaxol-7-xyloside | 944.084 | 68 |
| **136** | 10-Debenzoyl-2alpha-acetoxybrevifoliol | 566.688 | 40 |
| **137** | 10-Debenzoyl-10-acetyltaxachinin C | 786.915 | 57 |
| **138** | 10-Debenzoylbrefoliol | 512.599 | 37 |
| **139** | 10-Debenzoyltaxachinin C | 744.878 | 54 |
| **140** | 10-Hydroxyacetylbaccatin 6 | 662.773 | 47 |
| **141** | 13-Acetyl-13-decinnamoyltaxchinin B | 726.816 | 52 |
| **142** | 13-Acetylbrevifoliol | 598.689 | 43 |
| **143** | 13-deacetoxy-13,15-epoxy-11(15-1)-abeo-13-epi-baccatin 6 | 680.791 | 49 |
| **144** | 13-Deoxo-13alpha-acetyloxy-1-deoxy-nor-taxine B | 625.803 | 45 |
| **145** | 13-Deoxo-13alpha-acetyloxy-1-deoxy-taxine B | 639.830 | 46 |
| **146** | 13-Deoxo-13alpha-acetyloxytaxine B | 655.829 | 47 |
| **147** | 13-epi-10-Deacetylbaccatin III | 544.641 | 39 |
| **148** | 14beta-Hydroxy-10-deacetylbaccatin III | 560.640 | 40 |
| **149** | 19-Debenzoyl-19-acetyltaxinine M | 694.771 | 49 |
| **150** | 19-Hydroxy-7-epi-baccatin III | 616.704 | 44 |
| **151** | 19-Hydroxybaccatin III | 616.704 | 44 |
| **152** | Baccatin7 | 634.719 | 45 |
| **153** | Baccatin 4 | 642.695 | 45 |
| **154** | Baccatin 5 | 686.792 | 48 |
| **155** | Baccatin 6 | 732.864 | 52 |
| **156** | Baccatin IV | 736.852 | 52 |
| **157** | Baccatin V | 586.634 | 42 |
| **158** | Brevifoliol | 556.652 | 40 |
| **159** | Canadensene | 594.654 | 42 |
| **160** | Cephalomannine | 831.912 | 60 |
| **161** | Deaminoacyltaxine A | 450.528 | 32 |
| **162** | Decinnamoyl-1-hydroxytaxinine J | 664.789 | 47 |
| **163** | Docetaxel | 807.890 | 58 |
| **164** | N-Debenzoyl-N-butanoyltaxol(Taxol D) | 831.956 | 60 |
| **165** | N-Methyltaxol C | 861.982 | 62 |
| **166** | Paclitaxel | 853.918 | 62 |
| **167** | Tasxucin | 625.111 | 43 |

| | | | |
|---|---|---|---|
| **168** | Taxa-4(20), 11-diene-5 alpha, 9 alpha, 10 beta, 13 alpha-tetrol | 336.472 | 24 |
| **169** | Taxa-4-(20), 11-diene-1beta, 2alpha, 5alpha, 19-tetraol-9alpha, 10beta, 13alpha-triacetate | 552.661 | 39 |
| **170** | Taxa-4-(20), 11-diene-2alpha, 5alpha, 7beta, 9alpha, 10beta, 13alpha-hexaol hexaacetate | 704.854 | 50 |
| **171** | Taxa-4-(20), 11-diene-2alpha, 5alpha, 7beta, 9alpha, 10beta-pentaol 7alpha, 9alpha, 10beta-triacetate-2alpha-alpha-methylbutryate | 632.835 | 45 |
| **172** | Taxa-4-(20), 11-diene-2alpha, 5alpha, 7beta, 10beta-tetraol-5alpha, 7beta, 10beta-triacetate-2alpha-alpha-methylbutryate | 616.836 | 44 |
| **173** | Taxa-4-(20), 11-diene-2alpha, 5alpha, 9alpha, 10beta, 13alpha-pentaol pentaacetate | 632.791 | 45 |
| **174** | Taxa-4-(20), 11-diene-5alpha, 7beta, 9alpha, 10beta, 13alpha-pentaol pentaacetate | 632.791 | 45 |
| **175** | Taxa-4-(20), 11-diene-5alpha, 9alpha, 10beta, 13alpha-tetraol-9alpha, 10beta-diacetate | 448.600 | 32 |
| **176** | Taxa-4-(20), 11-diene- 5alpha-hydroxy-1beta, 7beta, 9alpha, 10beta-tetraacetate | 576.727 | 41 |
| **177** | Taxa-4-(20), 11-diene- 5alpha-hydroxy-9alpha, 10beta, 13 alpha-triacetate | 504.664 | 36 |
| **178** | Taxachitriene A | 827.921 | 59 |
| **179** | Taxachitriene B | 636.691 | 45 |
| **180** | Taxacustin | 568.616 | 40 |
| **181** | Taxacustone | 450.528 | 32 |
| **182** | Taxagifine | 498.525 | 35 |
| **183** | Taxauyunnanine C | 504.620 | 36 |
| **184** | Taxayuntin | 672.724 | 48 |
| **185** | Taxayuntin A | 650.721 | 47 |
| **186** | Taxayuntin E | 630.687 | 45 |
| **187** | Taxayuntin F | 630.687 | 45 |
| **188** | Taxchin A | 638.707 | 45 |
| **189** | Taxchin B | 768.853 | 55 |
| **190** | Taxchinin C | 847.014 | 62 |
| **191** | Taxchinin D | 656.725 | 47 |
| **192** | Taxchinin E | 744.834 | 54 |
| **193** | Taxchinin G | 552.617 | 39 |
| **194** | Taxchinin I | 744.878 | 54 |
| **195** | Taxchinin J | 760.833 | 55 |
| **196** | Taxchinin K | 776.832 | 56 |
| **197** | Taxchinin A | 614.688 | 44 |
| **198** | Taxchinin B | 802.870 | 58 |
| **199** | Taxine A | 641.758 | 46 |
| **200** | Taxine B | 583.722 | 42 |
| **201** | Taxinine A | 476.566 | 34 |
| **202** | Taxinine B | 664.748 | 48 |
| **203** | Taxinine E | 650.765 | 47 |
| **204** | Taxinine J | 708.801 | 51 |
| **205** | Taxinine K | 476.566 | 34 |
| **206** | Taxinine L | 528.603 | 37 |
| **207** | Taxinine M | 714.805 | 51 |
| **208** | Taxol-2', 7-diacetate | 966.134 | 70 |

| | | | |
|---|---|---|---|
| **209** | Taxuchin A | 652.690 | 46 |
| **210** | Taxumairol A | 716.777 | 51 |
| **211** | Taxumairol C | 526.579 | 37 |
| **212** | Taxumairol D | 610.653 | 43 |
| **213** | Taxumairol E | 596.670 | 42 |
| **214** | Taxusoine U | 552.617 | 39 |
| **215** | Taxuspinanane A | 861.982 | 62 |
| **216** | Taxuspinanane B | 612.672 | 44 |
| **217** | Taxuspinanane C | 544.597 | 39 |
| **218** | Taxuspine A | 526.582 | 38 |
| **219** | Taxuspine C | 766.837 | 55 |
| **220** | Taxuspine E | 588.650 | 42 |
| **221** | Taxuspine H | 651.797 | 47 |
| **222** | Taxuspine J | 666.764 | 48 |
| **223** | Taxuspine K | 610.653 | 43 |
| **224** | Taxuspine L | 638.707 | 45 |
| **225** | Taxuspine M | 624.727 | 45 |
| **226** | Taxuspine N | 847.955 | 61 |
| **227** | Taxuspine O | 508.564 | 36 |
| **228** | Taxuspine P | 769.885 | 55 |
| **229** | Taxuspine Q | 650.718 | 46 |
| **230** | Taxuspine S | 712.745 | 51 |
| **231** | Taxuspine T | 712.745 | 51 |
| **232** | Taxuspine W | 492.565 | 35 |
| **233** | Taxuspine X | 766.837 | 55 |
| **234** | Taxuspine Y | 554.636 | 40 |
| **235** | Taxuspine Z | 653.813 | 47 |
| **236** | Taxuspine R | 654.706 | 46 |
| **237** | Taxuyunnanine B | 604.737 | 43 |
| **238** | Taxuyunnanine D | 402.531 | 29 |
| **239** | Taxuyunnanine E | 630.687 | 45 |
| **240** | Taxuyunnanine F | 610.653 | 43 |
| **241** | Taxuyunnanine G | 420.546 | 30 |
| **242** | Taxuyunnanine H | 434.573 | 31 |
| **243** | Taxuyunnanine I | 448.600 | 32 |
| **244** | Taxuyunnanine J | 362.510 | 26 |
| **245** | Triacetyl-5-decinnamoyltaxicin I | 534.646 | 38 |
| **246** | Wallifoliol | 458.507 | 33 |
| **247** | Yunantaxusin A | 690.739 | 49 |
| **248** | Yunnanxol | 750.794 | 54 |
| **249** | 10-Deacetylbaccatin III | 544.590 | 39 |
| **250** | Baccatin III | 586.627 | 42 |
| **251** | Taxamedin A | 666.755 | 48 |
| **252** | Taxayuntin G | 570.626 | 40 |
| **253** | Taxuchin B | 625.103 | 43 |
| **254** | Taxuspine U | 552.611 | 39 |

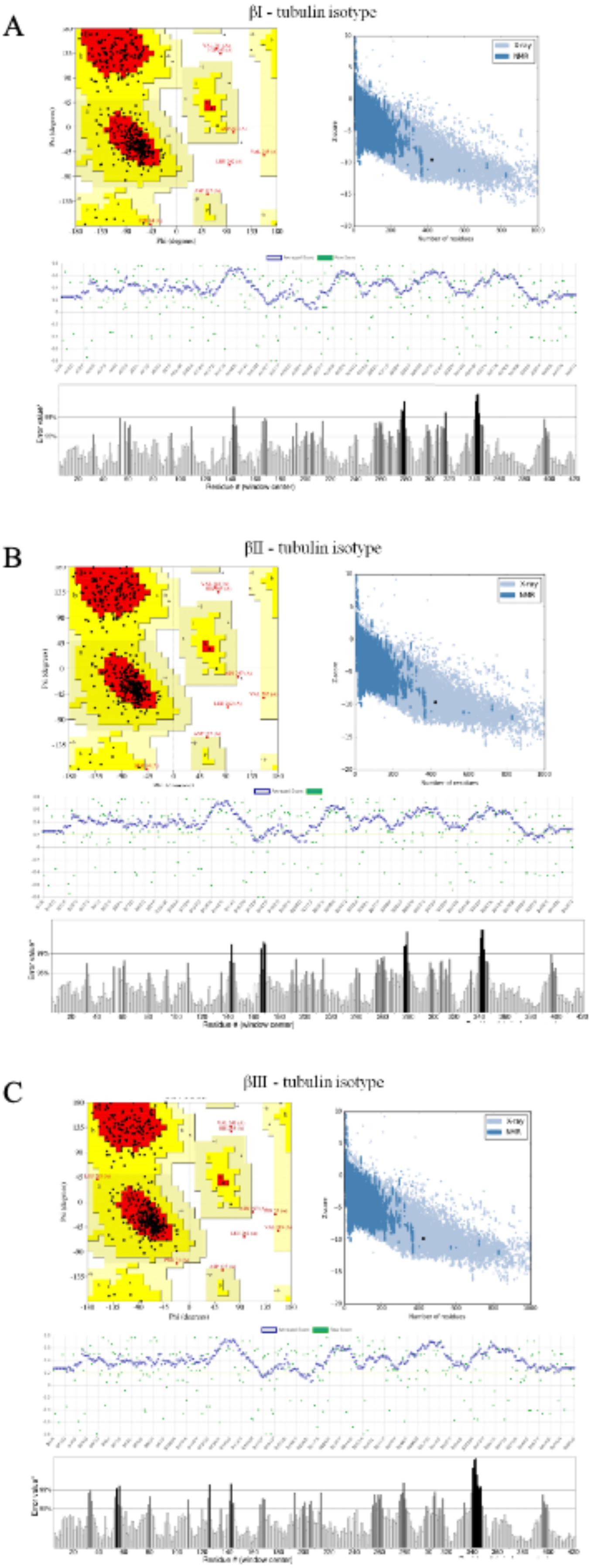

A
βI - tubulin isotype
Psi (degrees)
Phi (degrees)
X-ray
NMR
Z-score
Number of residues
Averaged Score
Raw Score
Error value*
Residue # (window center)
B
βII - tubulin isotype
Psi (degrees)
X-ray
NMR
Z-score
Number of residues
Averaged Score
Error value*
Residue # (window center)
C
βIII - tubulin isotype
Psi (degrees)
Phi (degrees)
X-ray
NMR
Z-score
Number of residues
Averaged Score
Raw Score
Error value*
Residue # (window center)

**D** βIV - tubulin isotype

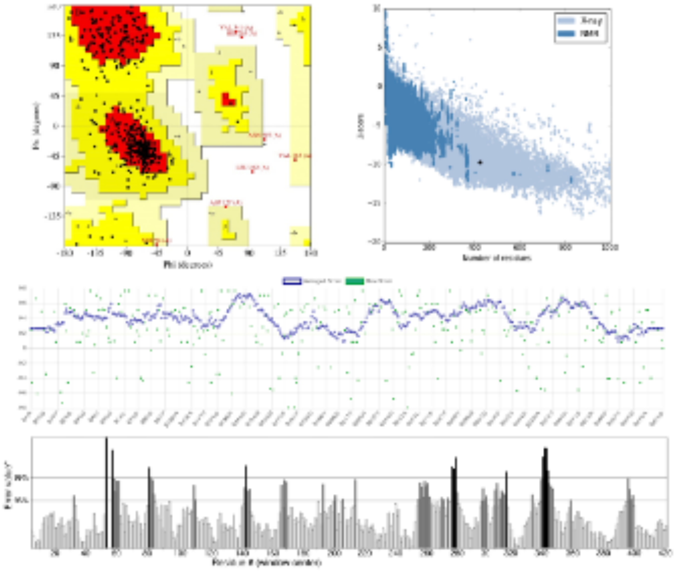


**E** βV - tubulin isotype

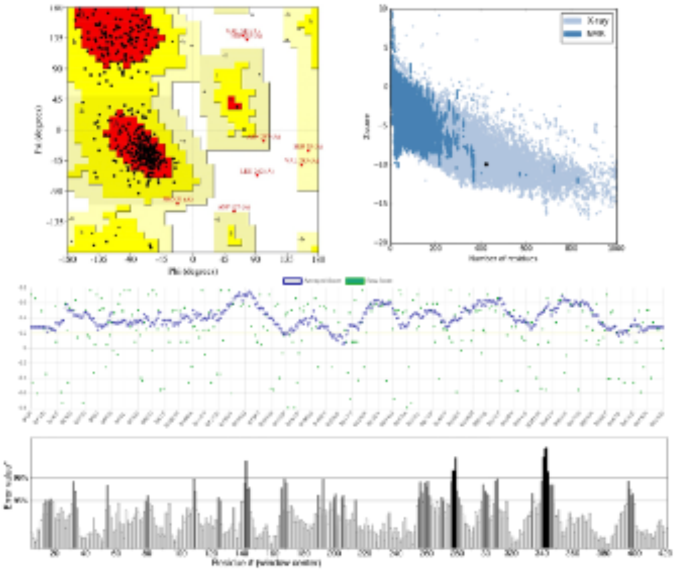


**F** βVI - tubulin isotype

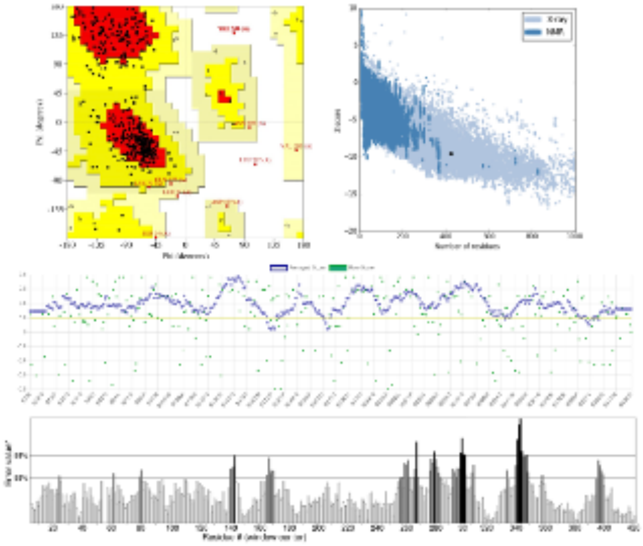

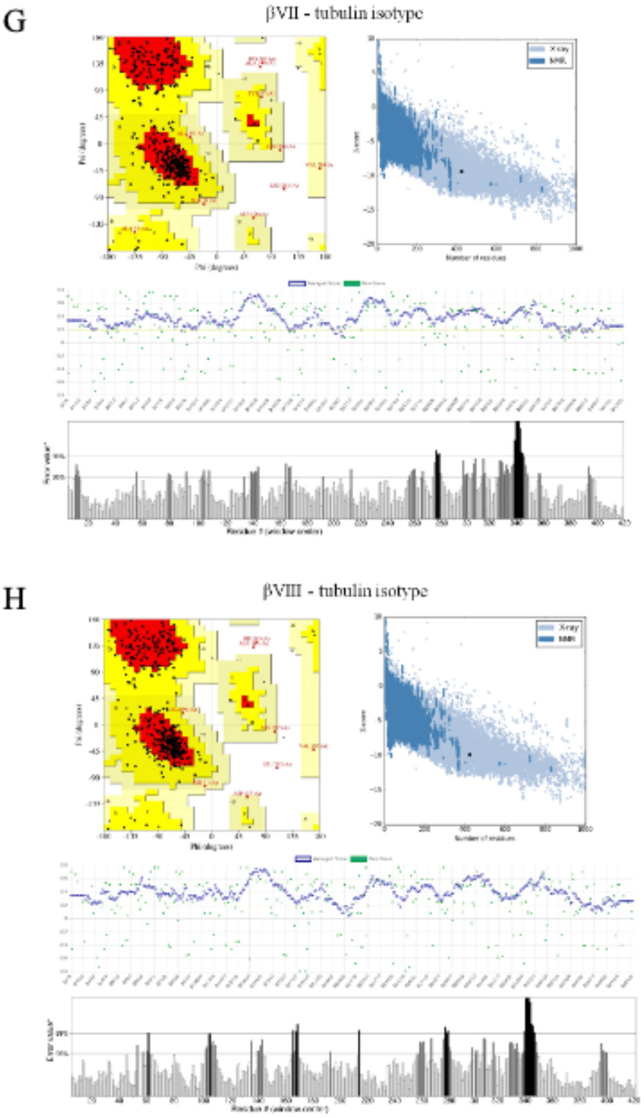


**Supplementary Fig. S1.** Validation of predicted three-dimensional structures of β-tubulin isotypes (A: βI, B: βII, C: βIII, D: βIV, E: βV, F: βVI, G: βVII, and H: βVIII) was demonstrated by Ramachandran plot, Z-score, Verify 3D and ERRAT analysis.

**Supplementary Table S2.** Consensus score ($C_{score}$) of taxanes docked against β-tubulin isotypes and anti-apoptotic proteins.

| S.No. | β-tubulin isotypes | | | | | | | | Anti-apoptotic proteins | | |
|---|---|---|---|---|---|---|---|---|---|---|---|
| | **βI** | **βII** | **βIII** | **βIV** | **βV** | **βVI** | **βVII** | **βVIII** | **BCL2** | **MCL-1** | **BCL-XL** |
| **1** | 0.3178 | 0.6688 | 0.6129 | 0.5487 | 0.5817 | 0.5973 | 0.4297 | 0.6128 | 0.6351 | 0.7492 | 0.6613 |
| **2** | 0.4760 | 0.6301 | 0.5868 | 0.4035 | 0.5491 | 0.5754 | 0.5200 | 0.5364 | 0.6309 | 0.7528 | 0.6444 |
| **3** | 0.3635 | 0.5323 | 0.4329 | 0.4426 | 0.3923 | 0.3732 | 0.2902 | 0.2908 | 0.4740 | 0.5343 | 0.6759 |
| **4** | 0.6024 | 0.7876 | 0.7110 | 0.6622 | 0.7413 | 0.6890 | 0.7254 | 0.6803 | 0.5911 | 0.7797 | 0.8157 |
| **5** | 0.5155 | 0.6755 | 0.5911 | 0.5714 | 0.6723 | 0.5323 | 0.4643 | 0.5828 | 0.6265 | 0.5461 | 0.7078 |
| **6** | 0.4161 | 0.5894 | 0.5521 | 0.4179 | 0.5506 | 0.4957 | 0.3632 | 0.4346 | 0.6058 | 0.5558 | 0.6023 |
| **7** | 0.5388 | 0.7436 | 0.6497 | 0.6074 | 0.6242 | 0.5758 | 0.4937 | 0.7187 | 0.5520 | 0.7940 | 0.6880 |
| **8** | 0.5560 | 0.7652 | 0.6880 | 0.6777 | 0.6797 | 0.6849 | 0.6474 | 0.7067 | 0.6884 | 0.7007 | 0.6923 |
| **9** | 0.4840 | 0.7141 | 0.5766 | 0.5473 | 0.6133 | 0.5951 | 0.5926 | 0.5923 | 0.5873 | 0.6062 | 0.6775 |
| **10** | 0.3829 | 0.5217 | 0.3609 | 0.4592 | 0.3753 | 0.3647 | 0.5310 | 0.4486 | 0.6438 | 0.5414 | 0.5435 |
| **11** | 0.5099 | 0.7013 | 0.5519 | 0.5456 | 0.5666 | 0.5224 | 0.4375 | 0.5102 | 0.5345 | 0.5541 | 0.5561 |
| **12** | 0.0428 | 0.3557 | 0.2103 | 0.1670 | 0.2453 | 0.2801 | 0.1489 | 0.2277 | 0.4337 | 0.4459 | 0.3680 |
| **13** | 0.6124 | 0.7969 | 0.6566 | 0.5966 | 0.7183 | 0.5949 | 0.5909 | 0.6089 | 0.7622 | 0.6557 | 0.6832 |
| **14** | 0.5678 | 0.6977 | 0.6704 | 0.5281 | 0.5335 | 0.6528 | 0.6485 | 0.6734 | 0.8475 | 0.2652 | 0.8034 |
| **15** | 0.5180 | 0.6941 | 0.5676 | 0.5938 | 0.5402 | 0.4010 | 0.4774 | 0.4945 | 0.4410 | 0.5940 | 0.5945 |
| **16** | 0.6324 | 0.8364 | 0.7627 | 0.7692 | 0.7097 | 0.7153 | 0.6620 | 0.8069 | 0.7200 | 0.5556 | 0.8823 |
| **17** | 0.4877 | 0.6426 | 0.5136 | 0.6312 | 0.5022 | 0.5030 | 0.5872 | 0.5291 | 0.5134 | 0.5492 | 0.6193 |
| **18** | 0.4589 | 0.6640 | 0.5755 | 0.5138 | 0.5697 | 0.5116 | 0.5321 | 0.4455 | 0.4733 | 0.4886 | 0.6029 |
| **19** | 0.3815 | 0.6404 | 0.4908 | 0.6453 | 0.4342 | 0.4694 | 0.3760 | 0.4196 | 0.5406 | 0.5541 | 0.5312 |
| **20** | 0.1733 | 0.5188 | 0.3929 | 0.3508 | 0.3958 | 0.3976 | 0.2529 | 0.3483 | 0.4697 | 0.4844 | 0.5442 |
| **21** | 0.5964 | 0.7918 | 0.6254 | 0.6449 | 0.6937 | 0.6325 | 0.7740 | 0.7484 | 0.7093 | 0.5996 | 0.8053 |
| **22** | 0.4065 | 0.6484 | 0.3829 | 0.4418 | 0.5372 | 0.5100 | 0.4763 | 0.4654 | 0.5770 | 0.4608 | 0.6620 |
| **23** | 0.2052 | 0.5519 | 0.3806 | 0.3858 | 0.4917 | 0.4139 | 0.3040 | 0.2298 | 0.4720 | 0.5593 | 0.5100 |
| **24** | 0.5360 | 0.7039 | 0.6343 | 0.6666 | 0.6390 | 0.5738 | 0.7199 | 0.5404 | 0.7334 | 0.6479 | 0.7184 |
| **25** | 0.4116 | 0.6796 | 0.5124 | 0.6038 | 0.5417 | 0.5060 | 0.4217 | 0.5001 | 0.5922 | 0.5662 | 0.6644 |
| **26** | 0.5114 | 0.7213 | 0.7400 | 0.5891 | 0.6872 | 0.6190 | 0.7079 | 0.6282 | 0.4977 | 0.6546 | 0.6844 |
| **27** | 0.6013 | 0.8346 | 0.6626 | 0.6200 | 0.6532 | 0.6982 | 0.7548 | 0.7242 | 0.7773 | 0.7534 | 0.8088 |
| **28** | 0.7593 | 0.7883 | 0.7592 | 0.8309 | 0.7854 | 0.9403 | 0.7648 | 0.7926 | 0.8461 | 0.8815 | 0.7693 |
| **29** | 0.4780 | 0.6972 | 0.6152 | 0.5530 | 0.6150 | 0.5591 | 0.5359 | 0.5603 | 0.6614 | 0.6884 | 0.6903 |
| **30** | 0.3249 | 0.6201 | 0.4446 | 0.4950 | 0.4672 | 0.5123 | 0.4667 | 0.5434 | 0.5984 | 0.6293 | 0.5694 |
| **31** | 0.5768 | 0.7754 | 0.6873 | 0.6825 | 0.6954 | 0.6738 | 0.8146 | 0.7837 | 0.7162 | 0.7654 | 0.7857 |
| **32** | 0.6029 | 0.7988 | 0.7360 | 0.6062 | 0.7402 | 0.7765 | 0.7370 | 0.8140 | 0.8048 | 0.7125 | 0.8625 |
| **33** | 0.6064 | 0.7000 | 0.6275 | 0.6449 | 0.6633 | 0.6302 | 0.5315 | 0.7020 | 0.5910 | 0.6286 | 0.6919 |
| **34** | 0.5284 | 0.7937 | 0.6362 | 0.6562 | 0.6377 | 0.6123 | 0.6443 | 0.6001 | 0.6883 | 0.7727 | 0.6977 |
| **35** | 0.6938 | 0.7701 | 0.6990 | 0.7395 | 0.7246 | 0.7634 | 0.8112 | 0.7813 | 0.7015 | 0.7942 | 0.8381 |
| **36** | 0.7969 | 0.9167 | 0.8833 | 0.8910 | 0.8598 | 0.8227 | 0.7709 | 0.8001 | 0.7990 | 0.9499 | 0.7692 |
| **37** | 0.6507 | 0.7910 | 0.6427 | 0.7327 | 0.6963 | 0.6265 | 0.6856 | 0.7422 | 0.6922 | 0.8013 | 0.7866 |
| **38** | 0.6736 | 0.7932 | 0.8354 | 0.7567 | 0.7634 | 0.6918 | 0.8751 | 0.9163 | 0.7196 | 0.7890 | 0.8036 |
| **39** | 0.5226 | 0.6983 | 0.6061 | 0.5214 | 0.6182 | 0.6574 | 0.5663 | 0.6239 | 0.6695 | 0.7536 | 0.7846 |
| **40** | 0.5422 | 0.7570 | 0.7461 | 0.6475 | 0.7566 | 0.6900 | 0.6208 | 0.7269 | 0.6827 | 0.7040 | 0.6995 |
| **41** | 0.4758 | 0.7273 | 0.6265 | 0.5683 | 0.6093 | 0.6244 | 0.5981 | 0.5980 | 0.6237 | 0.7293 | 0.7398 |
| **42** | 0.4595 | 0.7472 | 0.6060 | 0.5701 | 0.6194 | 0.5683 | 0.5700 | 0.6843 | 0.4998 | 0.6437 | 0.6285 |
| **43** | 0.4695 | 0.7075 | 0.6022 | 0.5339 | 0.5499 | 0.6227 | 0.6351 | 0.5142 | 0.7861 | 0.9036 | 0.7734 |
| **44** | 0.4467 | 0.6919 | 0.4705 | 0.4581 | 0.5482 | 0.5486 | 0.4928 | 0.4937 | 0.5123 | 0.5399 | 0.5677 |
| **45** | 0.6315 | 0.7570 | 0.6246 | 0.6433 | 0.5799 | 0.6263 | 0.6348 | 0.5796 | 0.6555 | 0.5764 | 0.7162 |
| **46** | 0.6040 | 0.7621 | 0.6787 | 0.6817 | 0.6679 | 0.5655 | 0.6457 | 0.6586 | 0.5835 | 0.6700 | 0.7477 |
| **47** | 0.4087 | 0.6878 | 0.5237 | 0.4988 | 0.5320 | 0.5804 | 0.5013 | 0.5618 | 0.6008 | 0.6938 | 0.6307 |
| **48** | 0.4295 | 0.7220 | 0.4834 | 0.5457 | 0.5473 | 0.4796 | 0.5521 | 0.5165 | 0.5903 | 0.7489 | 0.6898 |
| **49** | 0.2728 | 0.6463 | 0.4313 | 0.4655 | 0.5286 | 0.5325 | 0.3555 | 0.3810 | 0.6821 | 0.5739 | 0.6510 |
| **50** | 0.4716 | 0.7430 | 0.5654 | 0.6120 | 0.6065 | 0.6639 | 0.4844 | 0.5741 | 0.7030 | 0.6256 | 0.7337 |
| **51** | 0.7868 | 0.8074 | 0.7373 | 0.7454 | 0.7512 | 0.6095 | 0.8116 | 0.6214 | 0.5854 | 0.8306 | 0.7621 |
| **52** | 0.5063 | 0.6553 | 0.6055 | 0.5321 | 0.5270 | 0.6524 | 0.6783 | 0.6590 | 0.6274 | 0.7896 | 0.6939 |
| **53** | 0.6925 | 0.8780 | 0.8183 | 0.7327 | 0.7241 | 0.6467 | 0.5242 | 0.7214 | 0.6726 | 0.7967 | 0.7923 |
| **54** | 0.5010 | 0.6297 | 0.5871 | 0.5365 | 0.6227 | 0.5297 | 0.5926 | 0.5553 | 0.7648 | 0.5882 | 0.6478 |
| **55** | 0.5199 | 0.6955 | 0.5709 | 0.5432 | 0.5602 | 0.4511 | 0.5164 | 0.4726 | 0.6446 | 0.5810 | 0.7149 |
| **56** | 0.2380 | 0.5446 | 0.3172 | 0.3414 | 0.3827 | 0.2689 | 0.3207 | 0.2853 | 0.5128 | 0.4928 | 0.5597 |
| **57** | 0.6116 | 0.7494 | 0.7715 | 0.7615 | 0.7035 | 0.6933 | 0.6136 | 0.6683 | 0.6489 | 0.7389 | 0.7523 |
| **58** | 0.3822 | 0.6758 | 0.6556 | 0.4683 | 0.6033 | 0.4740 | 0.6118 | 0.5272 | 0.5809 | 0.6028 | 0.6653 |
| **59** | 0.6997 | 0.8327 | 0.7477 | 0.7352 | 0.7593 | 0.6673 | 0.6792 | 0.7968 | 0.7826 | 0.7986 | 0.6789 |
| **60** | 0.7408 | 0.8268 | 0.7812 | 0.7002 | 0.7439 | 0.5620 | 0.7580 | 0.7423 | 0.6773 | 0.7866 | 0.7629 |
| **61** | 0.6709 | 0.8542 | 0.7728 | 0.7023 | 0.7061 | 0.7189 | 0.7633 | 0.7870 | 0.6867 | 0.8249 | 0.7679 |
| **62** | 0.7540 | 0.8213 | 0.7714 | 0.7950 | 0.7573 | 0.6871 | 0.7340 | 0.8158 | 0.7420 | 0.8239 | 0.7460 |
| **63** | 0.6035 | 0.7679 | 0.7062 | 0.6818 | 0.7055 | 0.6902 | 0.6954 | 0.7253 | 0.7936 | 0.7355 | 0.7468 |
| **64** | 0.7987 | 0.9228 | 0.8627 | 0.8098 | 0.8368 | 0.6846 | 0.8741 | 0.9266 | 0.7237 | 0.9280 | 0.7520 |
| **65** | 0.6806 | 0.8298 | 0.7448 | 0.7002 | 0.6862 | 0.6982 | 0.6990 | 0.6934 | 0.6248 | 0.6822 | 0.6676 |
| **66** | 0.5131 | 0.7329 | 0.6112 | 0.6319 | 0.6750 | 0.4706 | 0.6556 | 0.6097 | 0.6494 | 0.5795 | 0.6678 |
| **67** | 0.3096 | 0.6392 | 0.5874 | 0.6246 | 0.4372 | 0.5886 | 0.5256 | 0.5808 | 0.5291 | 0.6939 | 0.6305 |
| **68** | 0.3378 | 0.5519 | 0.4785 | 0.3826 | 0.4228 | 0.4007 | 0.3938 | 0.3849 | 0.5019 | 0.5869 | 0.5436 |

| | | | | | | | | | | | |
|---|---|---|---|---|---|---|---|---|---|---|---|
| **69** | 0.2185 | 0.5019 | 0.4185 | 0.3299 | 0.4342 | 0.3556 | 0.3009 | 0.3198 | 0.5002 | 0.5166 | 0.5712 |
| **70** | 0.3718 | 0.6246 | 0.5563 | 0.3797 | 0.4888 | 0.5344 | 0.3827 | 0.4713 | 0.5320 | 0.4535 | 0.5923 |
| **71** | 0.5311 | 0.6459 | 0.5958 | 0.5655 | 0.7382 | 0.6025 | 0.5734 | 0.7413 | 0.5748 | 0.5995 | 0.6356 |
| **72** | 0.4901 | 0.6066 | 0.5555 | 0.5916 | 0.5996 | 0.4446 | 0.3169 | 0.3431 | 0.5495 | 0.5168 | 0.6488 |
| **73** | 0.3751 | 0.6313 | 0.4926 | 0.4760 | 0.4633 | 0.5321 | 0.4371 | 0.5086 | 0.6067 | 0.2386 | 0.6932 |
| **74** | 0.5241 | 0.7154 | 0.6068 | 0.6042 | 0.5971 | 0.5046 | 0.6197 | 0.6828 | 0.7924 | 0.6282 | 0.7041 |
| **75** | 0.4798 | 0.7259 | 0.5882 | 0.5476 | 0.6000 | 0.4909 | 0.5239 | 0.5962 | 0.5399 | 0.5816 | 0.5924 |
| **76** | 0.4158 | 0.6314 | 0.5301 | 0.3889 | 0.5315 | 0.5527 | 0.3850 | 0.4783 | 0.4432 | 0.2518 | 0.6248 |
| **77** | 0.5301 | 0.7281 | 0.6184 | 0.5910 | 0.5205 | 0.5829 | 0.5926 | 0.5759 | 0.6695 | 0.5934 | 0.7109 |
| **78** | 0.5830 | 0.7828 | 0.6070 | 0.5985 | 0.6293 | 0.5621 | 0.5982 | 0.6521 | 0.7334 | 0.6167 | 0.6795 |
| **79** | 0.8216 | 0.8500 | 0.7907 | 0.7621 | 0.7175 | 0.7028 | 0.6164 | 0.6925 | 0.6803 | 0.9349 | 0.7577 |
| **80** | 0.4413 | 0.6826 | 0.5686 | 0.5474 | 0.5580 | 0.4761 | 0.5091 | 0.5694 | 0.6498 | 0.5786 | 0.6641 |
| **81** | 0.4661 | 0.6337 | 0.5552 | 0.5142 | 0.5213 | 0.5175 | 0.3827 | 0.5371 | 0.5452 | 0.7002 | 0.6277 |
| **82** | 0.5118 | 0.6398 | 0.4999 | 0.5005 | 0.5662 | 0.4234 | 0.4935 | 0.5156 | 0.5755 | 0.6657 | 0.5943 |
| **83** | 0.5974 | 0.7685 | 0.6690 | 0.6320 | 0.6316 | 0.7494 | 0.6870 | 0.7917 | 0.6607 | 0.7533 | 0.7935 |
| **84** | 0.4844 | 0.6644 | 0.5950 | 0.5410 | 0.5871 | 0.4737 | 0.4800 | 0.4739 | 0.6993 | 0.5687 | 0.7116 |
| **85** | 0.3765 | 0.6823 | 0.5388 | 0.5195 | 0.5915 | 0.5364 | 0.5216 | 0.5241 | 0.6407 | 0.6461 | 0.7577 |
| **86** | 0.5830 | 0.6769 | 0.2207 | 0.6226 | 0.7286 | 0.6603 | 0.5522 | 0.5813 | 0.7530 | 0.6235 | 0.7969 |
| **87** | 0.5817 | 0.7100 | 0.6146 | 0.7336 | 0.5465 | 0.5811 | 0.4923 | 0.6175 | 0.6753 | 0.7360 | 0.8455 |
| **88** | 0.5676 | 0.7014 | 0.7058 | 0.4571 | 0.6001 | 0.6278 | 0.5209 | 0.6003 | 0.7758 | 0.5329 | 0.8045 |
| **89** | 0.5788 | 0.6810 | 0.6335 | 0.5669 | 0.6801 | 0.5193 | 0.4252 | 0.6235 | 0.6455 | 0.7064 | 0.6616 |
| **90** | 0.5638 | 0.7168 | 0.5868 | 0.4756 | 0.5413 | 0.5610 | 0.4586 | 0.5931 | 0.6109 | 0.6364 | 0.6285 |
| **91** | 0.5849 | 0.7083 | 0.7062 | 0.5942 | 0.6774 | 0.5685 | 0.4835 | 0.4935 | 0.5533 | 0.5506 | 0.4320 |
| **92** | 0.5520 | 0.8058 | 0.7766 | 0.5176 | 0.7361 | 0.6860 | 0.7808 | 0.5943 | 0.7167 | 0.6826 | 0.7114 |
| **93** | 0.5378 | 0.7035 | 0.6840 | 0.5706 | 0.6258 | 0.6254 | 0.5191 | 0.6896 | 0.6654 | 0.7197 | 0.6895 |
| **94** | 0.6034 | 0.8186 | 0.6859 | 0.6853 | 0.7144 | 0.6060 | 0.6548 | 0.6013 | 0.7108 | 0.5061 | 0.7037 |
| **95** | 0.2082 | 0.6027 | 0.4578 | 0.4251 | 0.2645 | 0.2969 | 0.3058 | 0.2953 | 0.3918 | 0.4883 | 0.6405 |
| **96** | 0.5098 | 0.6618 | 0.5092 | 0.5223 | 0.5835 | 0.4100 | 0.2873 | 0.6258 | 0.4687 | 0.3253 | 0.4806 |
| **97** | 0.1694 | 0.5181 | 0.4620 | 0.5122 | 0.4944 | 0.0569 | 0.4379 | 0.6134 | 0.5570 | 0.2629 | 0.6114 |
| **98** | 0.5538 | 0.6304 | 0.6897 | 0.4252 | 0.5331 | 0.4150 | 0.3643 | 0.4974 | 0.5914 | 0.2285 | 0.6517 |
| **99** | 0.3019 | 0.2045 | 0.6538 | 0.3107 | 0.5204 | 0.5366 | 0.6880 | 0.4873 | 0.7331 | 0.6103 | 0.6182 |
| **100** | 0.1791 | 0.5116 | 0.4102 | 0.3685 | 0.5080 | 0.3700 | 0.3971 | 0.2937 | 0.5089 | 0.4232 | 0.6298 |
| **101** | 0.3445 | 0.5830 | 0.5406 | 0.5480 | 0.4798 | 0.1694 | 0.2821 | 0.2623 | 0.4904 | 0.4553 | 0.5653 |
| **102** | 0.4504 | 0.5902 | 0.6497 | 0.7037 | 0.5301 | 0.4529 | 0.5418 | 0.5557 | 0.5270 | 0.3582 | 0.5494 |
| **103** | 0.4511 | 0.6351 | 0.5472 | 0.4225 | 0.5570 | 0.4522 | 0.4202 | 0.4113 | 0.6797 | 0.5741 | 0.6643 |
| **104** | 0.6888 | 0.8290 | 0.9009 | 0.6751 | 0.8312 | 0.8790 | 0.6941 | 0.8496 | 0.8403 | 1.0000 | 0.7411 |
| **105** | 0.4621 | 0.7123 | 0.5600 | 0.4963 | 0.5788 | 0.5168 | 0.5183 | 0.5651 | 0.4046 | 0.6522 | 0.6776 |
| **106** | 0.6658 | 0.8010 | 0.7512 | 0.6629 | 0.7220 | 0.6711 | 0.7059 | 0.7348 | 0.6223 | 0.6887 | 0.7266 |
| **107** | 0.4146 | 0.6329 | 0.5362 | 0.5318 | 0.5059 | 0.5083 | 0.5829 | 0.5796 | 0.7149 | 0.4082 | 0.7130 |
| **108** | 0.6308 | 0.7792 | 0.6752 | 0.5436 | 0.7672 | 0.7732 | 0.6998 | 0.8121 | 0.5482 | 0.5651 | 0.7622 |
| **109** | 0.4561 | 0.6293 | 0.4512 | 0.3420 | 0.4260 | 0.4373 | 0.4289 | 0.5311 | 0.6524 | 0.5578 | 0.6774 |
| **110** | 0.4262 | 0.7344 | 0.6625 | 0.6124 | 0.5512 | 0.6341 | 0.4381 | 0.5138 | 0.6178 | 0.7604 | 0.7767 |
| **111** | 0.5908 | 0.7560 | 0.7259 | 0.6327 | 0.7300 | 0.5941 | 0.6721 | 0.6956 | 0.6610 | 0.5553 | 0.6540 |
| **112** | 0.3923 | 0.6849 | 0.6028 | 0.5851 | 0.5449 | 0.4649 | 0.4962 | 0.5545 | 0.6664 | 0.6181 | 0.6950 |
| **113** | 0.5727 | 0.7967 | 0.6782 | 0.5809 | 0.7128 | 0.6448 | 0.6236 | 0.6786 | 0.5891 | 0.5462 | 0.7828 |
| **114** | 0.4845 | 0.6894 | 0.7319 | 0.5421 | 0.6221 | 0.5955 | 0.4629 | 0.5683 | 0.5998 | 0.7201 | 0.7103 |
| **115** | 0.3374 | 0.6776 | 0.4658 | 0.4918 | 0.4455 | 0.4314 | 0.4666 | 0.5443 | 0.5648 | 0.5346 | 0.4956 |
| **116** | 0.5702 | 0.7930 | 0.6413 | 0.6718 | 0.6626 | 0.5768 | 0.6267 | 0.6820 | 0.6849 | 0.5522 | 0.7742 |
| **117** | 0.6044 | 0.7532 | 0.6751 | 0.5930 | 0.6257 | 0.7749 | 0.5935 | 0.6948 | 0.6425 | 0.5635 | 0.7370 |
| **118** | 0.5224 | 0.7667 | 0.6382 | 0.7073 | 0.6225 | 0.5110 | 0.5136 | 0.5879 | 0.6441 | 0.6006 | 0.6786 |
| **119** | 0.6678 | 0.6025 | 0.6964 | 0.7246 | 0.6396 | 0.6976 | 0.6305 | 0.6566 | 0.7111 | 0.8555 | 0.7565 |
| **120** | 0.6306 | 0.8210 | 0.7394 | 0.7637 | 0.7471 | 0.7172 | 0.6957 | 0.8258 | 0.5669 | 0.7904 | 0.7703 |
| **121** | 0.4142 | 0.6894 | 0.5103 | 0.4007 | 0.6577 | 0.5625 | 0.5684 | 0.4393 | 0.6202 | 0.5803 | 0.6425 |
| **122** | 0.5002 | 0.7614 | 0.6803 | 0.6380 | 0.6768 | 0.6142 | 0.6368 | 0.5747 | 0.6427 | 0.5787 | 0.6639 |
| **123** | 0.7073 | 0.7727 | 0.7544 | 0.7579 | 0.7695 | 0.4885 | 0.5136 | 0.5647 | 0.6545 | 0.4487 | 0.6380 |
| **124** | 0.6239 | 0.7782 | 0.7271 | 0.6395 | 0.6118 | 0.6376 | 0.6029 | 0.5713 | 0.7023 | 0.7009 | 0.7210 |
| **125** | 0.7101 | 0.7085 | 0.6669 | 0.7748 | 0.6553 | 0.6866 | 0.6869 | 0.6345 | 0.5005 | 0.7473 | 0.7996 |
| **126** | 0.5621 | 0.7542 | 0.7057 | 0.6367 | 0.6090 | 0.6601 | 0.7059 | 0.8240 | 0.6045 | 0.6476 | 0.7506 |
| **127** | 0.4670 | 0.7580 | 0.6186 | 0.5482 | 0.5633 | 0.6371 | 0.6437 | 0.6629 | 0.7413 | 0.6010 | 0.7077 |
| **128** | 0.3791 | 0.6250 | 0.3978 | 0.3580 | 0.4591 | 0.4810 | 0.4088 | 0.5005 | 0.6282 | 0.5531 | 0.5989 |
| **129** | 0.5885 | 0.7037 | 0.7676 | 0.6435 | 0.6850 | 0.6154 | 0.6596 | 0.6597 | 0.7756 | 0.6259 | 0.8263 |
| **130** | 0.6853 | 0.7887 | 0.6873 | 0.6344 | 0.7212 | 0.5041 | 0.5990 | 0.4641 | 0.5888 | 0.5176 | 0.6626 |
| **131** | 0.5676 | 0.7999 | 0.5708 | 0.6752 | 0.7082 | 0.6744 | 0.6507 | 0.5977 | 0.6618 | 0.7961 | 0.7070 |
| **132** | 0.5516 | 0.6838 | 0.7428 | 0.5786 | 0.5613 | 0.6081 | 0.5944 | 0.6171 | 0.6974 | 0.7236 | 0.6253 |
| **133** | 0.4528 | 0.6850 | 0.6124 | 0.4300 | 0.2605 | 0.6087 | 0.4585 | 0.6368 | 0.5789 | 0.6562 | 0.7164 |
| **134** | 0.5350 | 0.6702 | 0.5019 | 0.5704 | 0.5963 | 0.6231 | 0.4402 | 0.5111 | 0.5829 | 0.4495 | 0.6927 |
| **135** | 0.5817 | 0.6453 | 0.5820 | 0.5677 | 0.7187 | 0.4384 | 0.6416 | 0.5054 | 0.6524 | 0.5187 | 0.6761 |
| **136** | 0.3552 | 0.6008 | 0.4312 | 0.3278 | 0.4867 | 0.5368 | 0.4136 | 0.4839 | 0.7063 | 0.5603 | 0.6054 |
| **137** | 0.5897 | 0.7007 | 0.6383 | 0.5837 | 0.6528 | 0.5296 | 0.6065 | 0.6306 | 0.5630 | 0.7178 | 0.6094 |
| **138** | 0.4688 | 0.7218 | 0.6283 | 0.5200 | 0.5979 | 0.6343 | 0.5382 | 0.5742 | 0.6739 | 0.6588 | 0.6819 |
| **139** | 0.7157 | 0.8045 | 0.7096 | 0.8199 | 0.8466 | 0.5839 | 0.6990 | 0.8525 | 0.7546 | 0.6357 | 0.6920 |
| **140** | 0.6909 | 0.7793 | 0.6892 | 0.7629 | 0.6933 | 0.5057 | 0.5074 | 0.6750 | 0.6191 | 0.5614 | 0.6222 |
| **141** | 0.4752 | 0.6646 | 0.5579 | 0.5693 | 0.5736 | 0.4813 | 0.5226 | 0.5593 | 0.6816 | 0.5695 | 0.6997 |
| **142** | 0.4543 | 0.6883 | 0.5964 | 0.4527 | 0.5412 | 0.5840 | 0.5837 | 0.5511 | 0.7385 | 0.5915 | 0.6923 |
| **143** | 0.5450 | 0.7317 | 0.6308 | 0.5686 | 0.6391 | 0.6477 | 0.5468 | 0.6431 | 0.6966 | 0.6291 | 0.6990 |

| | | | | | | | | | | | |
|---|---|---|---|---|---|---|---|---|---|---|---|
| **144** | 0.6915 | 0.8063 | 0.7218 | 0.7127 | 0.7071 | 0.6099 | 0.7989 | 0.7440 | 0.7290 | 0.8434 | 0.7347 |
| **145** | 0.7384 | 0.8484 | 0.7586 | 0.8113 | 0.7377 | 0.7133 | 0.8523 | 0.7516 | 0.6619 | 0.9375 | 0.7606 |
| **146** | 0.5325 | 0.7216 | 0.6702 | 0.6295 | 0.6640 | 0.6431 | 0.7687 | 0.6206 | 0.6296 | 0.7497 | 0.7315 |
| **147** | 0.5960 | 0.7925 | 0.5991 | 0.6424 | 0.6971 | 0.5655 | 0.6455 | 0.6431 | 0.7410 | 0.6514 | 0.7435 |
| **148** | 0.5534 | 0.7013 | 0.6268 | 0.5869 | 0.6018 | 0.5279 | 0.4655 | 0.5804 | 0.6393 | 0.6347 | 0.7112 |
| **149** | 0.3447 | 0.5873 | 0.4320 | 0.4146 | 0.4620 | 0.4601 | 0.4900 | 0.5433 | 0.6716 | 0.4878 | 0.6072 |
| **150** | 0.5919 | 0.7861 | 0.7392 | 0.6664 | 0.6824 | 0.6067 | 0.6623 | 0.5883 | 0.7079 | 0.6680 | 0.7797 |
| **151** | 0.5923 | 0.7172 | 0.7024 | 0.6025 | 0.6966 | 0.5684 | 0.5876 | 0.6428 | 0.6276 | 0.6085 | 0.7479 |
| **152** | 0.5238 | 0.7451 | 0.6165 | 0.5938 | 0.6381 | 0.4921 | 0.6730 | 0.6874 | 0.7057 | 0.6297 | 0.6843 |
| **153** | 0.3813 | 0.5676 | 0.4309 | 0.3255 | 0.4387 | 0.3907 | 0.3474 | 0.3732 | 0.3177 | 0.2393 | 0.5034 |
| **154** | 0.1686 | 0.4913 | 0.4575 | 0.2918 | 0.4092 | 0.4267 | 0.2655 | 0.2421 | 0.2851 | 0.4284 | 0.5328 |
| **155** | 0.4096 | 0.6924 | 0.5419 | 0.5408 | 0.6613 | 0.4883 | 0.5238 | 0.5397 | 0.6887 | 0.5900 | 0.6641 |
| **156** | 0.3854 | 0.6768 | 0.5959 | 0.4796 | 0.5618 | 0.4159 | 0.4003 | 0.4081 | 0.5524 | 0.5210 | 0.5679 |
| **157** | 0.4198 | 0.6732 | 0.5642 | 0.4642 | 0.5380 | 0.5789 | 0.4733 | 0.4810 | 0.6054 | 0.4591 | 0.6669 |
| **158** | 0.6086 | 0.7520 | 0.6299 | 0.5974 | 0.6474 | 0.6207 | 0.6238 | 0.6490 | 0.5475 | 0.6100 | 0.6704 |
| **159** | 0.4128 | 0.6760 | 0.4642 | 0.4350 | 0.5180 | 0.4276 | 0.5869 | 0.5189 | 0.5008 | 0.5466 | 0.5590 |
| **160** | 0.5503 | 0.6492 | 0.6064 | 0.6381 | 0.6052 | 0.4643 | 0.4225 | 0.5259 | 0.6089 | 0.4883 | 0.6975 |
| **161** | 0.4542 | 0.6921 | 0.5704 | 0.5277 | 0.5566 | 0.5693 | 0.4790 | 0.4978 | 0.6153 | 0.6572 | 0.6379 |
| **162** | 0.4861 | 0.6945 | 0.5491 | 0.4310 | 0.5705 | 0.5085 | 0.4581 | 0.6087 | 0.6198 | 0.5056 | 0.5813 |
| **163** | 0.5557 | 0.7123 | 0.5571 | 0.5588 | 0.6279 | 0.5520 | 0.4507 | 0.5448 | 0.1457 | 0.4763 | 0.6565 |
| **164** | 0.6346 | 0.6660 | 0.6145 | 0.4039 | 0.6169 | 0.4932 | 0.5837 | 0.5555 | 0.7688 | 0.6378 | 0.7797 |
| **165** | 0.3611 | 0.6586 | 0.5068 | 0.4157 | 0.5293 | 0.5768 | 0.4280 | 0.6696 | 0.5569 | 0.5011 | 0.6378 |
| **166** | 0.5123 | 0.6707 | 0.5954 | 0.6411 | 0.6767 | 0.5599 | 0.6624 | 0.6746 | 0.5840 | 0.5401 | 0.6828 |
| **167** | 0.4049 | 0.6326 | 0.4933 | 0.4426 | 0.5117 | 0.4334 | 0.4348 | 0.4755 | 0.5890 | 0.5035 | 0.6559 |
| **168** | 0.7069 | 0.9201 | 0.8289 | 0.7928 | 0.7883 | 0.8080 | 0.6847 | 0.7258 | 0.7956 | 0.8422 | 0.8514 |
| **169** | 0.4255 | 0.6645 | 0.5635 | 0.4797 | 0.5317 | 0.5240 | 0.4642 | 0.4986 | 0.3745 | 0.6280 | 0.6424 |
| **170** | 0.5494 | 0.6981 | 0.6274 | 0.5136 | 0.5517 | 0.4927 | 0.5183 | 0.5516 | 0.5885 | 0.6120 | 0.5879 |
| **171** | 0.5768 | 0.7669 | 0.6773 | 0.5701 | 0.7182 | 0.7462 | 0.6305 | 0.6905 | 0.8484 | 0.6696 | 0.7662 |
| **172** | 0.7757 | 0.8307 | 0.8181 | 0.7568 | 0.7881 | 0.7643 | 0.7282 | 0.7939 | 0.7714 | 0.7092 | 0.7802 |
| **173** | 0.6260 | 0.7825 | 0.6566 | 0.6624 | 0.6604 | 0.5773 | 0.5328 | 0.7303 | 0.7054 | 0.6374 | 0.6095 |
| **174** | 0.4902 | 0.6832 | 0.6415 | 0.6326 | 0.5501 | 0.5371 | 0.5207 | 0.5553 | 0.6414 | 0.6089 | 0.6691 |
| **175** | 0.5523 | 0.8297 | 0.7161 | 0.6332 | 0.7254 | 0.6920 | 0.6393 | 0.7057 | 0.7166 | 0.7174 | 0.7205 |
| **176** | 0.6354 | 0.7270 | 0.5711 | 0.5949 | 0.5491 | 0.6351 | 0.6146 | 0.6751 | 0.6964 | 0.6074 | 0.6755 |
| **177** | 0.7052 | 0.8510 | 0.7630 | 0.8001 | 0.7877 | 0.6114 | 0.8109 | 0.7853 | 0.5080 | 0.7233 | 0.8053 |
| **178** | 0.2729 | 0.5801 | 0.4449 | 0.4013 | 0.4663 | 0.3963 | 0.3363 | 0.4855 | 0.5041 | 0.5192 | 0.6387 |
| **179** | 0.2786 | 0.5265 | 0.4215 | 0.3776 | 0.4334 | 0.3664 | 0.3533 | 0.3394 | 0.6142 | 0.5895 | 0.6210 |
| **180** | 0.4969 | 0.6439 | 0.5134 | 0.4990 | 0.5521 | 0.3955 | 0.4800 | 0.5012 | 0.4586 | 0.5877 | 0.6110 |
| **181** | 0.4316 | 0.6819 | 0.5433 | 0.4778 | 0.5142 | 0.4829 | 0.4798 | 0.5310 | 0.5812 | 0.6061 | 0.6539 |
| **182** | 0.3740 | 0.6197 | 0.4501 | 0.4417 | 0.4776 | 0.5277 | 0.4484 | 0.4457 | 0.5233 | 0.5557 | 0.6259 |
| **183** | 0.4931 | 0.6950 | 0.5549 | 0.4785 | 0.5783 | 0.6429 | 0.5794 | 0.5841 | 0.6311 | 0.6817 | 0.7132 |
| **184** | 0.4349 | 0.6970 | 0.5318 | 0.5748 | 0.5689 | 0.6796 | 0.4951 | 0.5984 | 0.5392 | 0.5996 | 0.6376 |
| **185** | 0.5414 | 0.7167 | 0.5862 | 0.5242 | 0.6484 | 0.6526 | 0.6110 | 0.5432 | 0.5665 | 0.4649 | 0.5140 |
| **186** | 0.4520 | 0.6674 | 0.4081 | 0.4012 | 0.5451 | 0.5593 | 0.4155 | 0.4307 | 0.5662 | 0.5667 | 0.6449 |
| **187** | 0.3886 | 0.6400 | 0.4925 | 0.4611 | 0.4943 | 0.5080 | 0.5333 | 0.3756 | 0.5756 | 0.5043 | 0.6612 |
| **188** | 0.3372 | 0.5338 | 0.3521 | 0.3922 | 0.4448 | 0.4495 | 0.3599 | 0.3571 | 0.4302 | 0.3427 | 0.6165 |
| **189** | 0.4500 | 0.6320 | 0.4544 | 0.4967 | 0.5518 | 0.4864 | 0.4510 | 0.5580 | 0.4721 | 0.6699 | 0.5732 |
| **190** | 0.7410 | 0.7744 | 0.8686 | 0.7039 | 0.8892 | 0.7622 | 0.6290 | 0.7563 | 0.7363 | 0.6502 | 0.6929 |
| **191** | 0.5280 | 0.6573 | 0.5365 | 0.5573 | 0.5604 | 0.4697 | 0.3843 | 0.4944 | 0.6367 | 0.4852 | 0.7115 |
| **192** | 0.4474 | 0.6774 | 0.5879 | 0.4936 | 0.5836 | 0.5887 | 0.5301 | 0.4561 | 0.6035 | 0.7022 | 0.6275 |
| **193** | 0.3054 | 0.6140 | 0.4772 | 0.3802 | 0.5029 | 0.4245 | 0.3719 | 0.4152 | 0.5324 | 0.4492 | 0.5773 |
| **194** | 0.4933 | 0.7174 | 0.6729 | 0.5766 | 0.5806 | 0.6876 | 0.6218 | 0.6507 | 0.7649 | 0.6689 | 0.6784 |
| **195** | 0.5236 | 0.7225 | 0.5089 | 0.5698 | 0.5203 | 0.5111 | 0.5856 | 0.5908 | 0.5552 | 0.7490 | 0.6182 |
| **196** | 0.4475 | 0.6490 | 0.5096 | 0.5846 | 0.5862 | 0.4680 | 0.4510 | 0.5180 | 0.4490 | 0.5640 | 0.6657 |
| **197** | 0.5055 | 0.7074 | 0.6570 | 0.5432 | 0.6288 | 0.5479 | 0.7253 | 0.6861 | 0.5640 | 0.6462 | 0.6128 |
| **198** | 0.4145 | 0.6359 | 0.5075 | 0.5519 | 0.5465 | 0.4719 | 0.4137 | 0.5774 | 0.4296 | 0.6467 | 0.6174 |
| **199** | 0.5740 | 0.7261 | 0.5721 | 0.7305 | 0.6560 | 0.5344 | 0.7186 | 0.7711 | 0.6406 | 0.6612 | 0.7230 |
| **200** | 0.5811 | 0.7452 | 0.6264 | 0.7185 | 0.6888 | 0.6532 | 0.6333 | 0.5645 | 0.6933 | 0.7610 | 0.7587 |
| **201** | 0.3989 | 0.7208 | 0.5880 | 0.5397 | 0.5900 | 0.4935 | 0.5491 | 0.5913 | 0.6851 | 0.7019 | 0.7184 |
| **202** | 0.5245 | 0.7165 | 0.4792 | 0.5908 | 0.6890 | 0.5719 | 0.5047 | 0.6254 | 0.5359 | 0.7133 | 0.6350 |
| **203** | 0.5618 | 0.7639 | 0.6960 | 0.6748 | 0.6344 | 0.5797 | 0.6696 | 0.6839 | 0.6696 | 0.6931 | 0.7277 |
| **204** | 0.3888 | 0.5424 | 0.4980 | 0.2107 | 0.4351 | 0.4283 | 0.2935 | 0.4788 | 0.5067 | 0.6812 | 0.6826 |
| **205** | 0.3791 | 0.6662 | 0.5136 | 0.4336 | 0.5218 | 0.5615 | 0.3834 | 0.4612 | 0.6221 | 0.6056 | 0.6524 |
| **206** | 0.3810 | 0.6272 | 0.5231 | 0.4453 | 0.5233 | 0.5479 | 0.4602 | 0.4942 | 0.6619 | 0.5631 | 0.6168 |
| **207** | 0.3984 | 0.7049 | 0.5343 | 0.4372 | 0.5425 | 0.5079 | 0.4601 | 0.5433 | 0.5807 | 0.5747 | 0.5665 |
| **208** | 0.4664 | 0.6936 | 0.6955 | 0.5960 | 0.5615 | 0.4880 | 0.5241 | 0.5611 | 0.7359 | 0.4248 | 0.7516 |
| **209** | 0.2774 | 0.5762 | 0.3948 | 0.3355 | 0.4496 | 0.4903 | 0.2860 | 0.3631 | 0.4938 | 0.4601 | 0.5151 |
| **210** | 0.3671 | 0.6153 | 0.4716 | 0.5224 | 0.4823 | 0.4679 | 0.3230 | 0.3734 | 0.6180 | 0.4279 | 0.6175 |
| **211** | 0.3707 | 0.6586 | 0.5443 | 0.4060 | 0.4856 | 0.4506 | 0.4289 | 0.4120 | 0.5179 | 0.6126 | 0.5839 |
| **212** | 0.3625 | 0.6420 | 0.5162 | 0.4841 | 0.5443 | 0.6074 | 0.3972 | 0.4532 | 0.5111 | 0.5235 | 0.5302 |
| **213** | 0.3062 | 0.5591 | 0.3987 | 0.3742 | 0.3579 | 0.3844 | 0.3301 | 0.3768 | 0.4961 | 0.5570 | 0.5802 |
| **214** | 0.1794 | 0.5500 | 0.4003 | 0.2827 | 0.4758 | 0.4500 | 0.3814 | 0.4752 | 0.4949 | 0.5271 | 0.5802 |
| **215** | 0.5083 | 0.6637 | 0.6392 | 0.4454 | 0.5070 | 0.6450 | 0.4697 | 0.5924 | 0.5876 | 0.6187 | 0.7403 |
| **216** | 0.4921 | 0.7003 | 0.6201 | 0.5985 | 0.5678 | 0.5637 | 0.5888 | 0.5708 | 0.6346 | 0.5711 | 0.5807 |
| **217** | 0.5417 | 0.7325 | 0.6303 | 0.5840 | 0.6588 | 0.6764 | 0.4888 | 0.5543 | 0.3509 | 0.4421 | 0.6633 |
| **218** | 0.5428 | 0.7337 | 0.6028 | 0.5036 | 0.6015 | 0.5968 | 0.5702 | 0.6355 | 0.7680 | 0.6778 | 0.8474 |

| | | | | | | | | | | | |
|---|---|---|---|---|---|---|---|---|---|---|---|
| **219** | 0.6393 | 0.7010 | 0.6819 | 0.6572 | 0.6426 | 0.5304 | 0.5987 | 0.5961 | 0.6167 | 0.6660 | 0.6539 |
| **220** | 0.5577 | 0.6857 | 0.4680 | 0.5644 | 0.6274 | 0.5708 | 0.5908 | 0.4364 | 0.7050 | 0.5281 | 0.6651 |
| **221** | 0.5419 | 0.7488 | 0.6158 | 0.6501 | 0.6654 | 0.6209 | 0.6109 | 0.6464 | 0.7503 | 0.8179 | 0.7495 |
| **222** | 0.4232 | 0.6763 | 0.5736 | 0.4900 | 0.5955 | 0.5174 | 0.4689 | 0.5056 | 0.6165 | 0.6249 | 0.7151 |
| **223** | 0.3826 | 0.6107 | 0.4077 | 0.4434 | 0.4353 | 0.4455 | 0.5040 | 0.4502 | 0.4233 | 0.2993 | 0.5952 |
| **224** | 0.3074 | 0.5356 | 0.3829 | 0.3628 | 0.4419 | 0.4244 | 0.3550 | 0.3947 | 0.3095 | 0.4625 | 0.5301 |
| **225** | 0.5399 | 0.6783 | 0.5731 | 0.5102 | 0.4985 | 0.5910 | 0.4604 | 0.5402 | 0.5514 | 0.7472 | 0.6570 |
| **226** | 0.5496 | 0.6875 | 0.5829 | 0.5617 | 0.5156 | 0.5542 | 0.6021 | 0.6210 | 0.5617 | 0.7035 | 0.6784 |
| **227** | 0.4459 | 0.6290 | 0.4607 | 0.4091 | 0.4452 | 0.4502 | 0.3390 | 0.4346 | 0.5820 | 0.5945 | 0.6186 |
| **228** | 0.3299 | 0.6450 | 0.5026 | 0.4772 | 0.4974 | 0.4558 | 0.4956 | 0.4450 | 0.6013 | 0.6115 | 0.6704 |
| **229** | 0.4669 | 0.6830 | 0.5807 | 0.4992 | 0.5184 | 0.4500 | 0.5040 | 0.5464 | 0.5226 | 0.5373 | 0.5459 |
| **230** | 0.3689 | 0.6153 | 0.4790 | 0.4882 | 0.5118 | 0.4107 | 0.4439 | 0.5361 | 0.5694 | 0.3637 | 0.5964 |
| **231** | 0.3731 | 0.5688 | 0.4788 | 0.3977 | 0.4904 | 0.4869 | 0.3349 | 0.4214 | 0.4737 | 0.5921 | 0.5801 |
| **232** | 0.4871 | 0.7085 | 0.5921 | 0.5224 | 0.5983 | 0.5142 | 0.6188 | 0.5552 | 0.7285 | 0.5654 | 0.6950 |
| **233** | 0.4257 | 0.6383 | 0.5520 | 0.5362 | 0.5636 | 0.5846 | 0.4047 | 0.5275 | 0.6562 | 0.6255 | 0.1720 |
| **234** | 0.5154 | 0.7221 | 0.6090 | 0.5767 | 0.5885 | 0.6851 | 0.5989 | 0.5983 | 0.7380 | 0.6140 | 0.7227 |
| **235** | 0.4123 | 0.6911 | 0.5733 | 0.5567 | 0.5151 | 0.5933 | 0.3975 | 0.5561 | 0.6431 | 0.8132 | 0.7240 |
| **236** | 0.2335 | 0.5538 | 0.4641 | 0.4414 | 0.4481 | 0.3370 | 0.2954 | 0.3290 | 0.4400 | 0.5567 | 0.4256 |
| **237** | 0.5153 | 0.7087 | 0.6403 | 0.5896 | 0.6067 | 0.5291 | 0.5086 | 0.5433 | 0.6160 | 0.4503 | 0.6760 |
| **238** | 0.6622 | 0.8194 | 0.7123 | 0.7352 | 0.7480 | 0.7916 | 0.6798 | 0.7384 | 0.7963 | 0.7126 | 0.8771 |
| **239** | 0.4251 | 0.6844 | 0.6167 | 0.6062 | 0.5068 | 0.4026 | 0.4617 | 0.6417 | 0.6563 | 0.4685 | 0.6672 |
| **240** | 0.3553 | 0.5364 | 0.4652 | 0.3255 | 0.2029 | 0.4759 | 0.1141 | 0.1391 | 0.5144 | 0.5131 | 0.5325 |
| **241** | 0.6300 | 0.8423 | 0.7091 | 0.6699 | 0.6896 | 0.6986 | 0.5671 | 0.6991 | 0.6731 | 0.7623 | 0.7559 |
| **242** | 0.6796 | 0.7807 | 0.6759 | 0.7170 | 0.7274 | 0.6965 | 0.6504 | 0.6549 | 0.7869 | 0.7280 | 0.8405 |
| **243** | 0.5490 | 0.7929 | 0.6611 | 0.5682 | 0.5957 | 0.6923 | 0.5913 | 0.6606 | 0.6374 | 0.7749 | 0.7444 |
| **244** | 0.7292 | 0.8562 | 0.8277 | 0.8035 | 0.7829 | 0.7096 | 0.7299 | 0.7479 | 0.7722 | 0.7710 | 0.9395 |
| **245** | 0.4188 | 0.6752 | 0.5218 | 0.4469 | 0.5235 | 0.6277 | 0.4577 | 0.5255 | 0.6148 | 0.5990 | 0.6778 |
| **246** | 0.6141 | 0.8671 | 0.6466 | 0.6470 | 0.6730 | 0.7615 | 0.6889 | 0.6622 | 0.9261 | 0.8362 | 0.8367 |
| **247** | 0.3568 | 0.6129 | 0.5245 | 0.4394 | 0.5419 | 0.4298 | 0.2851 | 0.4100 | 0.5024 | 0.4765 | 0.6627 |
| **248** | 0.4159 | 0.6386 | 0.5531 | 0.5813 | 0.6098 | 0.5162 | 0.3302 | 0.5152 | 0.6960 | 0.3031 | 0.6785 |
| **249** | 0.5290 | 0.7149 | 0.5917 | 0.4938 | 0.5746 | 0.6229 | 0.5252 | 0.5367 | 0.7249 | 0.6633 | 0.6988 |
| **250** | 0.5171 | 0.6996 | 0.5948 | 0.5732 | 0.5779 | 0.5603 | 0.4727 | 0.5400 | 0.5480 | 0.5580 | 0.6137 |
| **251** | 0.5315 | 0.6671 | 0.5938 | 0.6147 | 0.6168 | 0.5966 | 0.5753 | 0.5905 | 0.6592 | 0.6731 | 0.6748 |
| **252** | 0.3532 | 0.5705 | 0.3861 | 0.3587 | 0.4563 | 0.4259 | 0.3281 | 0.3540 | 0.4675 | 0.6268 | 0.5403 |
| **253** | 0.4478 | 0.6254 | 0.5172 | 0.4759 | 0.5179 | 0.5031 | 0.4165 | 0.4904 | 0.6157 | 0.5146 | 0.6595 |
| **254** | 0.5695 | 0.7125 | 0.6241 | 0.5918 | 0.6095 | 0.5356 | 0.5126 | 0.5527 | 0.5526 | 0.6104 | 0.6518 |
